# TabulaTrack: Putting Few-Shot Cell Tracking on the Table

**DOI:** 10.64898/2026.12.16.774681

**Authors:** Teun A.P.M. Huijben, Jordão Bragantini, Loïc A. Royer

## Abstract

Tracking cells in live-microscopy videos is, to a large extent, a linking problem: deciding which detections in consecutive frames are the same cell, or its daughters. The best linking methods are neural networks trained on large sets of annotated lineages, and they have two limitations: (i) such annotations are scarce, especially in 3D, and (ii) every new organism, microscope or imaging setting requires fine-tuning. We introduce TabulaTrack, a cell tracking method that is never trained on tracking data. Every candidate link is written as a table row, a pretrained tabular foundation model, used as is, scores all rows in a single forward pass from a context of a few hundred labelled links, and an integer linear program assembles the scores into consistent lineages. Where trained methods fit their weights to annotated lineages, TabulaTrack learns in context: choosing the context replaces task-specific training, and we overrepresent the links that are hard to decide. On the hidden test set of the Cell Tracking Challenge, TabulaTrack ranks third on the official leaderboard (OP_CLB_ 0.916), within 0.014 of the best trained method, and first or tied first on 6 of 16 datasets. It runs with all nine tabular foundation models we tested, and its accuracy should improve as these models do. Most importantly, TabulaTrack needs very few annotations: on an out-of-distribution bacteria dataset, 34 interactively annotated links halve its tracking error and 56 reduce it by 75%, whereas a trained method fine-tuned on the same kind of annotations needs 134 links to halve its error and does not reach 75% within 400. This makes TabulaTrack well suited for interactive tracking of movies for which no ground truth exists.

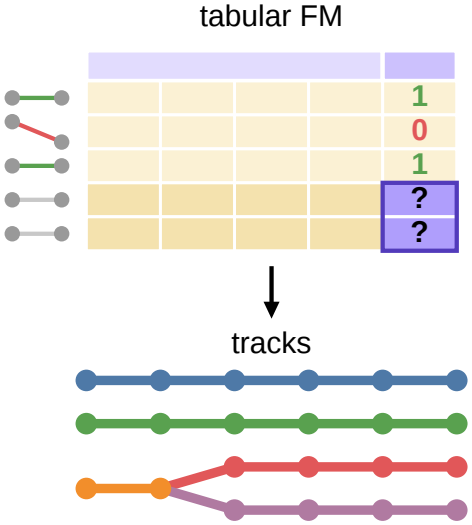

## 1. Introduction

Live-cell microscopy has become a driving force of biomedical research: it lets us watch cells move, divide and die across whole tissues, embryos, cell cultures and colonies, in two and three spatial dimensions over hours to days.^1–3^ To turn these recordings into measurements, every cell has to be followed through time and through its divisions. This step, cell tracking, comes before any analysis of cell behaviour or lineages.^4, 5^ Most tracking methods follow the tracking-by-detection approach: cells are segmented in every frame, and the detections are then linked across frames.^5, 6^ Cell segmentation has advanced rapidly with deep learning, with general models such as Cellpose, StarDist, InstanSeg and SAM-based methods.^7–12^ With good detections, tracking becomes to a large extent a linking problem: deciding, for every cell in frame *t*, which detection in frame *t* + 1 it has become, or which two it has divided into.

Linking methods follow three main strategies. Heuristic methods connect each detection to its nearest neighbour or solve a frame-to-frame assignment problem.^13–15^ Global methods select a consistent lineage from a candidate graph of all plausible links, with an integer linear program (ILP) or a network flow.^16–20^ Learned methods score each candidate link with a neural network trained on annotated lineages,^21–24^ and the best of them hand these scores to a global ILP. Learned methods rank highest on the benchmarks^6^ and keep improving as more annotated data becomes available, but this dependence on data is also their weakness. First, annotated lineages are scarce. The Cell Tracking Challenge (CTC), the main benchmark of the field,^5, 6^ provides full tracking ground truth for 16 datasets of two movies each, three of which are simulated, and 3D ground truth is scarcer still. Second, a model trained on one kind of data rarely transfers as is to a different organism, cell type, microscope or frame rate, and adapting it requires annotations, fine-tuning and a GPU for every new dataset.

Tabular foundation models offer a different route. A model such as TabPFN^25–27^ is a transformer pretrained once, on millions of synthetic tables, for a single task: given labelled rows and new, unlabelled rows of a table, predict the labels of the new rows. It does so in a single forward pass, without any training on the task at hand. This is called in-context learning: the labelled rows, the context, take the place of a training set. In-context learning is strongest where labelled data is limited.^27^ On the TabArena benchmark,^28^ tabular foundation models outperform the gradient-boosted trees that have long been the default for tables:^29–31^ the 18 best of 98 entries are tabular foundation models, and the best boosted tree ranks 24th.^32^ They are used well beyond machine learning,^33^ from medicine and drug discovery to materials, earth science, finance and biology.^34–41^ For cell tracking, we reasoned that link scoring suits these models for three reasons. First, a candidate link is naturally a row of numbers: the positions, sizes and intensities of its two detections, and how they change. Second, tracking labels are scarce, the regime in which in-context learning excels. Third, adapting such a model to new data means changing its context, not its weights. Because the model is used as is, every new and stronger tabular foundation model can be swapped in as soon as it is released, and the field moves fast: the ten best models on TabArena were all released in the last five months.^32^

Here we introduce TabulaTrack, a cell tracking method that is never trained on tracking data (Fig. 1). Every candidate link is written as a row, a pretrained tabular foundation model scores it from a context of a few hundred labelled links, and an ILP selects the lineage. What replaces task-specific training is the choice of the context, which we build to overrepresent the links that are hard to decide (Fig. 2). On the hidden test set of the CTC, TabulaTrack ranks third on the official leaderboard, 0.014 OP_CLB_ behind the best trained method, and on the training movies it matches HOCT^24^ when both link the same candidate graphs. The same pipeline runs with every tabular foundation model we tested (Fig. 3).

**Fig. 1.**
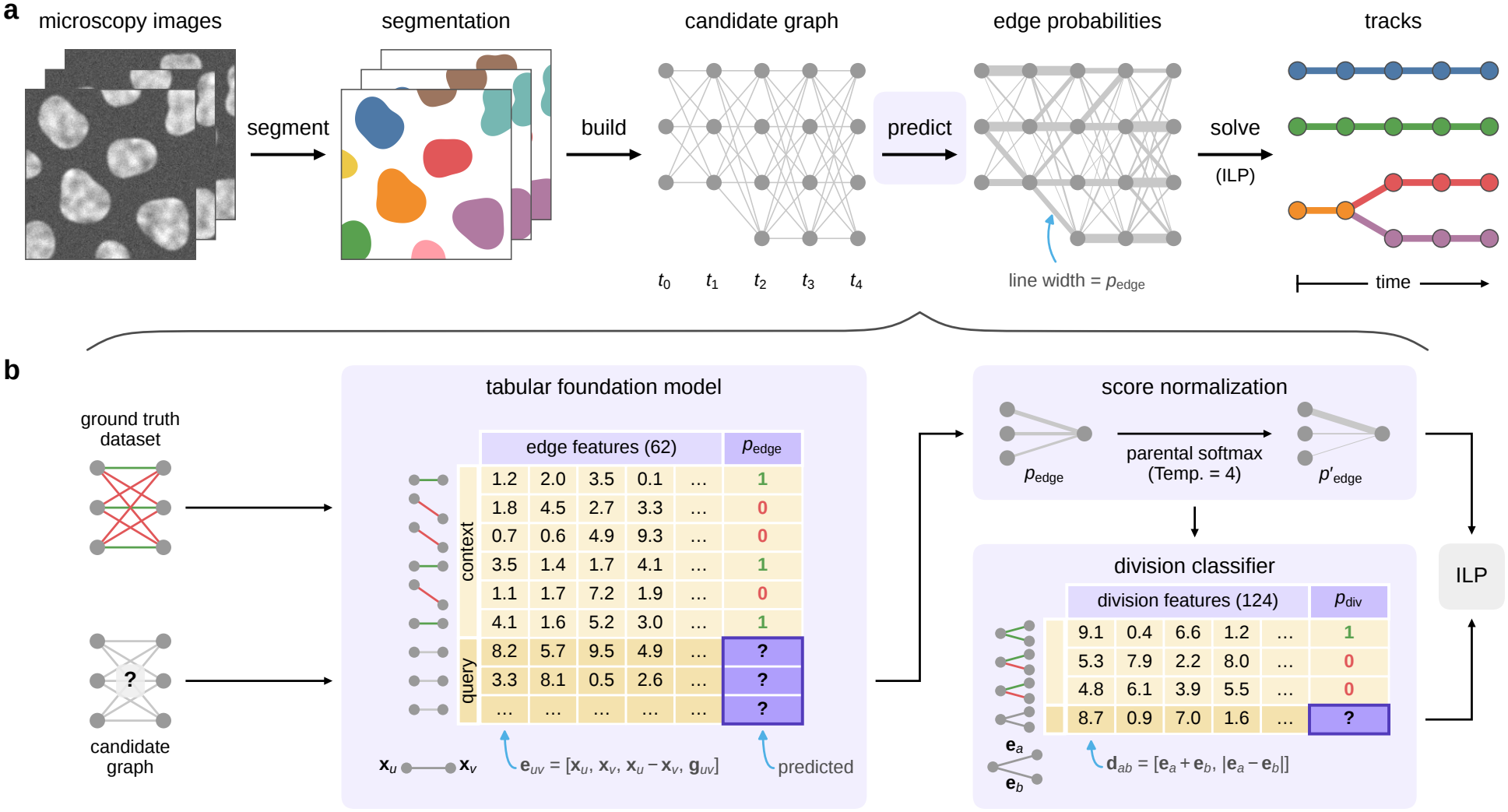
TabulaTrack overview. (a) In tracking by detection, cells are detected in every frame, each detection is linked to its nearest detections in the next frame (the candidate graph), every link gets a probability *p*_edge_ (line width), and an ILP selects the links that form valid lineages. (b) TabulaTrack takes over the link scoring. Every link becomes a table row of 62 features (Eq. (1)), labelled rows form the context, the rows of the movie to track are the queries, and a pretrained tabular foundation model predicts *p*_edge_ for all queries in one forward pass. The normalized 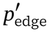 and a division probability *p*_div_ enter the ILP (Sec. 3).

**Fig. 2.**
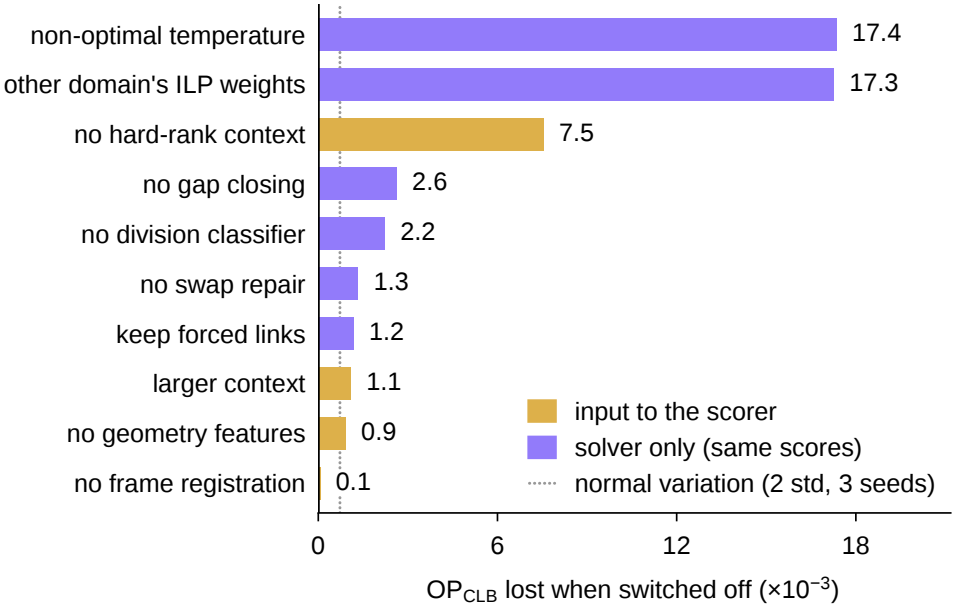
Contribution of each TabulaTrack component. Loss in OP_CLB_ on the 32 CTC movies when one component is switched off or changed, all others kept. Changes to the input of the scorer (yellow) are rescored with the same seed, changes to the solver only (purple) are solved again from the same scores. The dotted line shows twice the standard deviation of the full pipeline over three seeds.

**Fig. 3.**
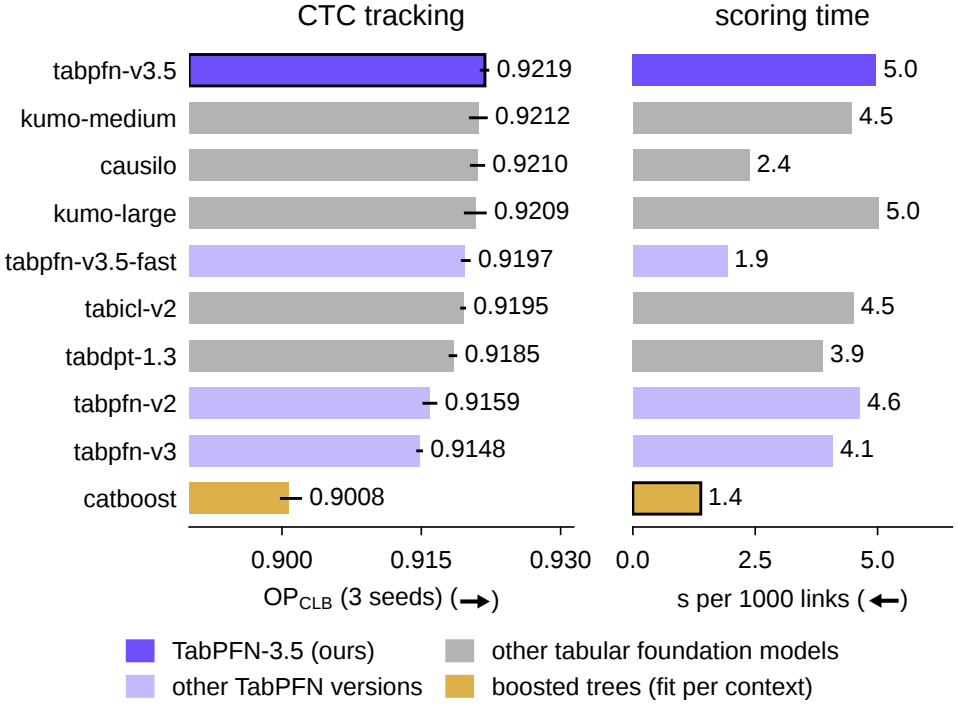
Any tabular foundation model can score the links. Tracking accuracy on the 32 CTC movies with the scorer as the only change (left), and time to score 1000 links (three context draws) on one GPU (right). CatBoost, fitted anew on every context, is the one model that is not pretrained. Accuracy is the mean over three seeds with the seed range (line), time is one run (seed 0). Per-model details in Fig. S4.

Because TabulaTrack learns in context, which works well with little labelled data, it is well suited to interactive tracking of data unlike any seen dataset. A user annotates a few suggested links, the annotations become the context, and the movie is scored and solved again, without a single gradient step. Few annotations are enough: on an out-of-distribution bacteria dataset, 34 annotated links halve the tracking error and 56 reduce it by 75%, whereas HOCT, fine-tuned on the same kind of annotations, needs 134 links to halve its error and does not reach 75% within 400 (Fig. 5).

Our contributions are:

- We cast the linking step of cell tracking as a **table prediction problem**, solved in context by an off-the-shelf tabular foundation model **without any training on tracking data** (Fig. 1).
- We show that **engineering the context** takes the place of task-specific training, and that overrepresenting the rare hard links handles the class imbalance of tracking (Fig. 2).
- We add a **pairwise division head**: a second in-context classifier scores pairs of links that leave the same cell, so that divisions are judged on both daughters together rather than link by link (Sec. 3.5 and Fig. 2).
- We **benchmark nine tabular foundation models** as link scorers and show that they outperform a gradient-boosted tree; any future model can be used as is (Fig. 3).
- We show that TabulaTrack tracks **out-of-distribution data from scratch**, from a single annotated link and a few interactively annotated links, on five public datasets unlike the CTC, and compare strategies to suggest the links to annotate (Figs. 5 and 6).

## 2 Related Work

### Tracking by detection and global linking

Frame-by-frame methods solve an assignment problem with the Hungarian method^42^ or with gap closing over a few frames,^13^ which remains the default in widely used tools such as TrackMate,^14, 15^ or follow each object with a Kalman filter.^43^ Global methods select a lineage consistent over the whole movie from a candidate graph, with integer programs or network flows,^16, 17, 44^ and scale to whole embryos ^18^ and multiple segmentation hypotheses.^19, 20^

### Learned link scoring

Link scores have been learned as the weights of an ILP,^45^ and with motion and position maps,^46^ graph neural networks,^21, 22, 47^ contrastive embeddings,^48^ mitosis-aware multi-hypothesis models,^49^ and transformers over detections^23^ or candidate links.^24^ They rank highest on the CTC, and all of them fit their parameters on annotated lineages. TabulaTrack keeps the features of Bragantini et al.^24^ but replaces the network by a pretrained tabular foundation model used in context.

### Multi-object tracking and video foundation models

In natural video, detections are associated through motion and appearance,^50–52^ as a learned graph problem,^53^ or end to end with transformers,^54, 55^ driven by large benchmarks.^56^ Microscopy movies offer few of these cues: cells are textureless and look nearly identical, so appearance cannot tell them apart; they are densely packed and move irregularly between frames that are minutes apart, so motion models fail; and they divide, which the one-to-one association of multi-object tracking does not allow. Without fine-tuning, SAM 2^57^ links cells well on the CTC but switches identities on long trajectories.^58^

### In-context learning and tabular foundation models

In-context learning, first shown in large language models,^59, 60^ was made explicit for supervised learning by prior-fitted networks.^25^ TabPFN brought it to tables,^26, 27^ followed by newer versions and other families,^61–69^ compared on TabArena;^28^ we use nine of them unchanged as link scorers (Sec. 4.3).

### Tabular foundation models on graphs

Graphs have been brought to tabular foundation models by turning nodes^70–72^ or links^73^ into rows, or by pretraining a prior-fitted network on synthetic graphs.^74^ The closest to our work, TFMLinker,^73^ encodes each link with a pretrained graph neural network and fine-tunes both the encoder and the tabular model. TabulaTrack fine-tunes nothing, builds its rows from geometry and intensity, and adds the constraints of a lineage through pair rows for divisions and an ILP. To our knowledge, tabular foundation models have not been used for tracking or data association before.

### Human-in-the-loop tracking

Several methods point the user to the decisions most likely to be wrong, by sampling solutions of a tracking ILP,^75^ by rules or calibrated error probabilities,^76, 77^ or by the sensitivity of a linear program to each edge,^78^ or simplify the candidate graph with each correction,^79^ but they do not learn from the corrections. ELEPHANT,^80^ Attrackt^81^ and HOCT^24^ do, by retraining, fine-tuning or refitting a model after every round. In TabulaTrack a correction is a new context row, and no weight is updated (Sec. 4.5).

## 3. Method

TabulaTrack keeps the candidate graph and the ILP of tracking by detection (Fig. 1a) and replaces only the link scores, which a pretrained tabular foundation model predicts in context from labelled rows (Fig. 1b).

### 3.1 Problem setup

We write the candidate graph as *G*_*C*_ = (*V* _*C*_, *E*_*C*_). Its nodes are the detections of the whole movie, and its edges (*u, v*) connect each target detection *v* in frame *t* + 1 to its *k* nearest source detections *u* in frame *t*, within a maximum distance (Sec. S1.1). Each detection *u* is described by 19 features, collected in a vector **x**_*u*_ ∈ ℝ^19^: its time, its position (*z, y, x*), its equivalent diameter, the minimum, maximum, mean and standard deviation of its intensity, the nine components of its inertia tensor, and its distance to the image border. Tracking selects the subset of edges with the lowest total cost, given the costs set by the ILP and the constraints of a lineage: every detection is the target of at most one selected link and the source of at most two, and two only when it divides. As in prior work,^23, 24^ we predict an edge probability *p*_edge_(*u, v*) ∈ [0, 1] for every candidate link and leave these combinatorial decisions to the ILP.

### 3.2 Links as table rows

For a candidate link (*u, v*) we build the row of edge features

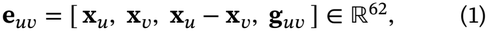

where **x**_*u*_ and **x**_*v*_ are the features of the source and the target, and **g**_*uv*_ holds five geometric quantities, such as the displacement in units of cell diameter and the change in size and intensity (Eq. (S1)). They state directly what decides a link, how far the cell moved relative to its size and how much it changed, and they are invariant to rotations in the (*y, x*) plane and mostly relative (displacement per cell diameter, ratios of size and intensity). Before building any row, we remove global stage motion between consecutive frames by registration, without labels (Sec. S1.1).

### 3.3 In-context link scoring

A pretrained tabular foundation model *f*, used as is, scores every candidate link of the movie in a single forward pass, given a context *C* = {(**e**_*k*_, *y*_*k*_)} of labelled rows (*y*_*k*_ = 1 for a true link, 0 otherwise):

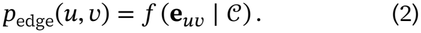

Tracking thus reduces to choosing the context, which comes from other annotated movies of the same kind (Sec. 4.1) or from links the user annotates in the movie itself (Sec. 4.5).

A uniform sample of true links is a poor context: 98.9% of the 315,813 true links of the 32 CTC movies go to the nearest candidate, so 500 random links contain about five of the cases where the model can fail. Where a trained model would reweight or augment its training data, we choose the context to overrepresent these hard cases. Each context combines 500 random true links with all divisions, 30% of the links whose source is not the nearest candidate, and the competing candidates of these links as guaranteed negatives (Sec. S1.2, Table S3). We draw three contexts and average the probabilities. *f* is TabPFN-3.5^61^ unless stated otherwise (Sec. 4.3).

### 3.4 Score normalization

A detection has at most one source, so we normalize the links that compete for the same target with a parental softmax,^23, 24^ written on the odds:

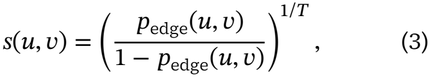

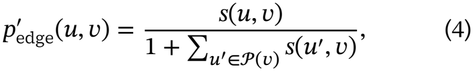

where *P*(*v*) is the set of candidate sources of target *v* and the 1 stands for *v* starting a new track. At *T* = 1 the model’s odds are used as they are and 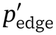 is calibrated (Sec. 4.4); a larger *T* shrinks the gaps between competitors. We use *T* = 4 (Fig. S5), because the ILP costs were tuned on flatter scores; the ILP then weighs sharp scores against the alternatives.

### 3.5 Division head

The parental softmax compares links into the same target, but the two daughters of a division leave the same source, so whether they move apart symmetrically, have similar sizes or split the mass of the parent is never seen. We therefore add a second in-context classifier that scores pairs of links leaving the same source (Fig. 1b). For two links *a* and *b* the pair row is

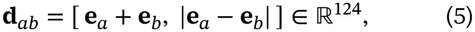

which does not depend on the order of the two daughters. Its context comes from the same labelled movie (Sec. S1.4). At inference, every source *u* with at least two candidate targets is scored on the two targets with the highest 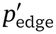; its output is the division probability *p*_div_ (*u*).

When this classifier is confident that *u* divides, we make a division at *u* cheaper in the ILP:

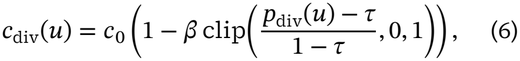

where *c*_0_ = 0.25 is the division cost of the ILP, *β* = 0.4 and τ = 0.9; the cost is never raised. A cheaper division does not create one: the ILP still needs two daughter links that support it.

### 3.6 Solving and post-processing

The normalized scores 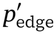, the probabilities of having no source and the division costs of Eq. (6) are passed to the ILP of Bragantini et al.,^24^ which we use unchanged, with the same weights on all 16 CTC datasets (Sec. S1.5 and Table S5). We then repair its solution: we undo likely identity swaps, delete selected links the model considered very unlikely, and, on the CTC, bridge one-frame gaps from missed detections (Sec. S1.6).

## 4 Experiments

### 4.1 Cell Tracking Challenge submission

The Cell Linking Benchmark of the CTC^6^ contains 16 datasets, 9 in 2D and 7 in 3D, 13 of them real and 3 simulated, imaged with fluorescence, phase contrast, brightfield and DIC microscopy (Table S1 and Fig. S1). Each dataset has two annotated training movies and two test movies whose ground truth is hidden, with segmentation masks provided, so that only the linking is evaluated. On the training movies, we track each movie with the other movie of the same dataset as its context. For the hidden test movies, we pool both training movies as context; the challenge organizers, an independent third party, ran our code and evaluated the result. Our leaderboard entry is anonymous. We report OP_CLB_, the mean of the linking accuracy (LNK) and a biological measure (BIO)^5, 6^ (Sec. S1.8). All settings of the pipeline were chosen on the training movies.

Table 1 shows the scores of TabulaTrack on the hidden test movies next to the best submissions on the leaderboard. Over the 13 real datasets, TabulaTrack reaches an OP_CLB_ of 0.916 and ranks third, behind HOCT^24^ (0.930) and ByoTrack^43^ (0.923). The gap lies in the biological measure (BIO 0.851 against 0.875 for HOCT), not in the linking itself (LNK 0.980 against 0.985). Per dataset, TabulaTrack ranks first or tied first on 6 of the 16 datasets and in the top three on 11. On the training movies, where we can run HOCT on the same candidate graphs with the same gap filling, so that only the link scores differ, TabulaTrack scores 0.9219 ± 0.0004 against 0.9222 for HOCT (three seeds, Table S6).

**Table 1.** Cell Tracking Challenge, hidden test set. Official scores from the challenge organizers, three best submissions per dataset and measure (higher is better), TabulaTrack in bold (its leaderboard entry is anonymous). Superscripts identify the method, HOCT (H),^24^ Trackastra (T),^23^ MAMHT (M),^49^ TrackTour (R),^82^ ByoTrack (Y),^43^ Medical SAM2/SAM-Med3D (S),^83, 84^ zTrack (Z),^85^ MAGIK (G)^22^ and another anonymous submission (X). Unlabelled scores are ties between more methods than fit the column. Overall is the official generalizability score across the 13 real datasets. TabulaTrack averages three context draws. Leaderboard of 6 Nov. 2026.^86^

|  | OP<sub>CLB</sub> |  |  | LNK |  |  | BIO |  |  |
| Dataset | 1st | 2nd | 3rd | 1st | 2nd | 3rd | 1st | 2nd | 3rd |
|---|---|---|---|---|---|---|---|---|---|
| Overall | 0.930<sup>H</sup> | 0.923<sup>Y</sup> | **0.916** | 0.985<sup>H</sup> | 0.984<sup>Y</sup> | 0.981<sup>Z</sup> | 0.875<sup>H</sup> | 0.862<sup>Y</sup> | **0.851** |
| HSC | 0.873<sup>Y</sup> | 0.845<sup>H</sup> | **0.843** | 0.992<sup>H</sup> | 0.991<sup>Y</sup> | **0.989** | 0.756<sup>Y</sup> | 0.699<sup>H</sup> | **0.697** |
| MuSC | 0.902<sup>H</sup> | 0.894<sup>M</sup> | 0.889<sup>Y</sup> | 0.986<sup>H</sup> | 0.985<sup>R</sup> | 0.985<sup>Y</sup> | 0.819<sup>H</sup> | 0.806<sup>M</sup> | 0.794<sup>Y</sup> |
| HeLaDIC | 0.943<sup>H</sup> | 0.936<sup>T</sup> | 0.924<sup>R</sup> | 0.991<sup>H</sup> | 0.989<sup>Y</sup> | **0.988** | 0.895<sup>H</sup> | 0.885<sup>T</sup> | 0.863<sup>R</sup> |
| MSC | 0.837<sup>Y</sup> | 0.825<sup>H</sup> | 0.789<sup>T</sup> | 0.947<sup>Y</sup> | 0.936<sup>H</sup> | 0.927<sup>Z</sup> | 0.727<sup>Y</sup> | 0.713<sup>H</sup> | 0.657<sup>T</sup> |
| A549 | **1.000** | 1.000 | 1.000 | **1.000** | 1.000 | 1.000 | **1.000** | 1.000 | 1.000 |
| H157 | 1.000<sup>H</sup> | **0.993** | 0.993<sup>Y</sup> | 1.000<sup>H</sup> | **0.985** | 0.985 | **1.000** | 1.000<sup>H</sup> | 1.000<sup>Y</sup> |
| MDA231 | 0.929<sup>H</sup> | 0.921<sup>T</sup> | 0.916<sup>Y</sup> | 0.958<sup>T</sup> | 0.957<sup>H</sup> | 0.957<sup>Y</sup> | 0.902<sup>H</sup> | 0.883<sup>T</sup> | **0.876** |
| GOWT1 | 0.887<sup>Y</sup> | 0.882<sup>H</sup> | **0.860** | 0.986<sup>Y</sup> | 0.984<sup>Z</sup> | 0.982<sup>S</sup> | 0.788<sup>Y</sup> | 0.783<sup>H</sup> | **0.740** |
| HeLaFluo | **0.981** | 0.978<sup>H</sup> | 0.974<sup>Y</sup> | **0.997** | 0.997<sup>H</sup> | 0.996<sup>Y</sup> | **0.964** | 0.959<sup>H</sup> | 0.951<sup>Y</sup> |
| CE | 0.950<sup>X</sup> | 0.950<sup>H</sup> | **0.946** | **0.987** | 0.987<sup>X</sup> | 0.986<sup>H</sup> | 0.913<sup>H</sup> | 0.913<sup>X</sup> | **0.904** |
| CHO | 0.974<sup>T</sup> | 0.962<sup>H</sup> | 0.953<sup>S</sup> | 0.993<sup>H</sup> | 0.993<sup>T</sup> | 0.993<sup>Z</sup> | 0.955<sup>T</sup> | 0.931<sup>H</sup> | 0.915<sup>S</sup> |
| U373 | 0.979<sup>R</sup> | 0.973<sup>G</sup> | **0.972** | 0.996<sup>G</sup> | **0.995** | 0.995 | 0.964<sup>R</sup> | **0.949** | 0.949 |
| PSC | **0.948** | 0.948<sup>H</sup> | 0.927<sup>Y</sup> | **0.995** | 0.994<sup>H</sup> | 0.992<sup>Y</sup> | 0.902<sup>H</sup> | **0.901** | 0.862<sup>Y</sup> |
| A549SIM | **1.000** | 1.000 | 1.000 | **1.000** | 1.000 | 1.000 | **1.000** | 1.000 | 1.000 |
| Fluo2DSIM+ | **0.989** | 0.988<sup>T</sup> | 0.983<sup>Y</sup> | **0.999** | 0.999<sup>T</sup> | 0.999<sup>G</sup> | **0.978** | 0.977<sup>T</sup> | 0.968<sup>Y</sup> |
| Fluo3DSIM+ | **0.994** | 0.993<sup>H</sup> | 0.992<sup>Y</sup> | **1.000** | 0.999<sup>H</sup> | 0.999<sup>Z</sup> | **0.988** | 0.988<sup>H</sup> | 0.984<sup>Y</sup> |

### 4.2 Ablating TabulaTrack’s pipeline

We switch off or change one component at a time on the 32 CTC training movies, with one seed (Fig. 2; a second dataset: Fig. S3). Every change but one costs more than the variation between seeds (0.7 × 10^−3^ OP_CLB_); the exception is frame registration, which does nothing on the CTC, whose stages barely move. The solver settings cost the most, with a temperature of 2 instead of 4 (17.4 × 10^−3^, Sec. 3.4) and the ILP weights of the bacteria (17.3 × 10^−3^). Among the inputs, the context of hard links matters most (7.5 × 10^−3^), and a context of 1000 links instead of 500 is no better (1.1 × 10^−3^ worse).

### 4.3 Different tabular foundation models

Because TabulaTrack is agnostic to its scorer, we replace TabPFN-3.5 by other tabular foundation models and keep everything else (Fig. 3): TabPFN-2,^27^ TabPFN-3^87^ and TabPFN-3.5-Fast,^61^ TabICL-2,^62^ TabDPT-1.3,^63^ Kumo-Tabular in two sizes^67^ and Causilo,^68^ each at its own default temperature (Sec. S1.3 and Table S4). CatBoost,^31^ not pretrained, is the reference. On the CTC, every foundation model tracks within 0.008 OP_CLB_ of TabPFN-3.5 (0.9148 to 0.9219), and every one of them outperforms CatBoost (0.9008) by at least 0.014 (per dataset and on a second dataset: Fig. S4 and Table S7). Causilo comes within 0.001 of TabPFN-3.5 (0.9210) in half the scoring time (2.4 against 5.0 s per 1000 links).

### 4.4 Calibration of the link scores

A link probability is calibrated when the links it scores at 0.7 are true 70% of the time. Calibration does not make tracking more accurate, but it makes its output more useful: it tells, without any ground truth, how many links of a movie are likely wrong and which ones, it lets one threshold mean the same on every dataset, as our post-processing assumes (Sec. S1.6), and it could rank the links an annotator should check (Sec. 4.5). Following Paul *et al*.,^88^ we compare TabulaTrack’s 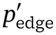 at *T* = 1 (the direct output of the model; *T* = 4 only serves the ILP, Sec. 3.4) with HOCT’s parental softmax on the same candidate graphs, before the ILP, by the expected calibration error (ECE; setup in Sec. S2.5).

TabulaTrack is better calibrated than HOCT on all 35 movies, 32 of the CTC and 3 of the bacteria, with a mean ECE of 0.005 against 0.027 (Figs. 4 and S6). HOCT’s probabilities are squeezed towards the middle: of its CTC links scored 0.3, 11% are true, and of those scored 0.64, 96%. The calibration comes from the context rather than from pretraining: CatBoost, fitted on the same rows, is about as well calibrated (ECE 0.006, Fig. 4b) but tracks far worse (Sec. 4.3), because it ranks the true source first less often on the few hard targets, whose true source is not the nearest candidate: 61% against 69% for TabulaTrack and 80% for HOCT (Fig. S8). Tracking depends on which candidate scores highest, calibration on whether its score is right.

**Fig. 4.**
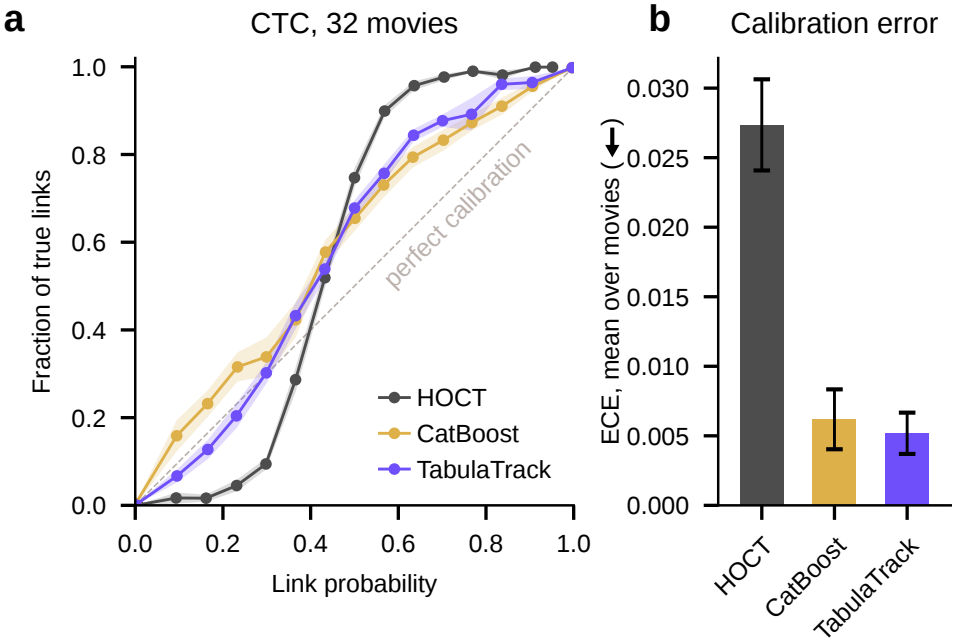
TabulaTrack’s link probabilities are better calibrated than HOCT’s. (a) Reliability diagram of all candidate links of the 32 CTC training movies before the ILP, for TabulaTrack 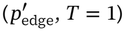, the same with CatBoost as scorer, and HOCT, on the same candidate graphs. The fraction of true links per bin (15 bins) is averaged over movies (seeds pooled), with the standard error as band and perfect calibration dashed. (b) Expected calibration error (ECE) per movie, mean ± standard error over 32 CTC and 3 bacteria movies. Most links fall in the first and last bins, which dominate the ECE. Bacteria and per movie in Fig. S6.

### 4.5 Interactive de-novo tracking

TabulaTrack can also track out-of-distribution data *de novo*, without any ground truth, by active learning:^45^ it suggests links, an annotator labels them, and the movie is scored and solved again, without updating any weights. We follow the incremental correction protocol of Bragantini et al.^24^ on dense *E. coli* monolayers that divide every few frames,^89^ very different from the CTC (Figs. S1 and S2), using the three validation movies (Table S2 and Sec. S1.9). TabulaTrack starts from a single true link and the false candidates it implies; HOCT starts from its model trained on the CTC and is fine-tuned in the same way as in its own evaluation. In each round, the method suggests 20 links, a simulated annotator labels them from the ground truth, and the labels enter the context; they are not fixed in the ILP. We also show Trackastra^23^ with the Attrackt fine-tuning,^81^ as reported in Bragantini et al.^24^ under a similar protocol (Sec. S1.9). We look at how fast the error falls with the first annotations, and where it ends.

On the bacteria, the first annotations help both methods alike. TabulaTrack and HOCT start at 1177 and 1413 AOGM (the weighted number of graph edits that turn a tracking into the ground truth), are level after 20 links (Fig. 5a, Table 2), and need 27 and 30 links for a 40% reduction. To halve the error, TabulaTrack needs 34 links and HOCT 134 (225 with its own uncertainty sampling). After that, HOCT levels off while TabulaTrack keeps improving (Fig. 5b): after 400 links it is better than with the full context of the 22 training movies (7.7 AOGM) and level with HOCT trained on all of them (4.7). Trackastra with Attrackt goes from 4951 to 4657 AOGM after 340 annotated cells.

**Table 2.**
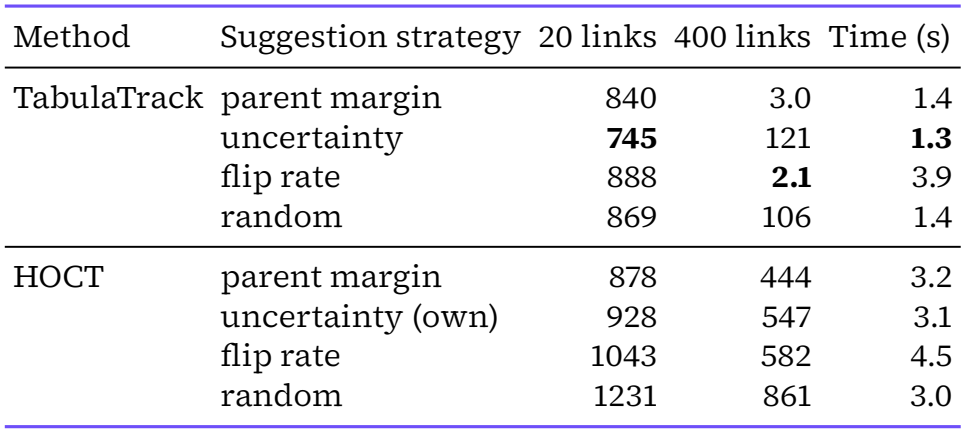
De-novo tracking, error after 20 and 400 annotated links. AOGM per movie (lower is better), mean of the 3 bacteria validation movies; best per column in bold. HOCT’s own uncertainty sampling runs as published, without the false links implied by each true answer. Time is in seconds per round of 20 links (RTX 3090, recA/151031-03). TabulaTrack’s uncertainty and flip rate are balanced (Table S10). TabulaTrack is the mean of three seeds, HOCT one run.

**Fig. 5.**
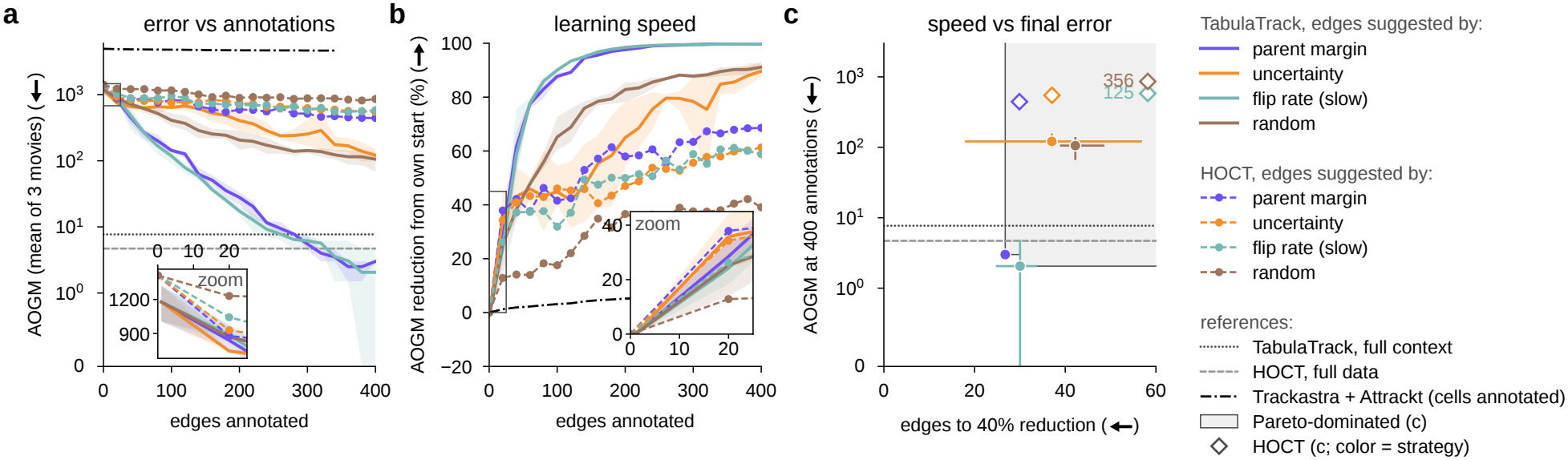
Interactive de-novo tracking from a single annotated link. Mean of the 3 bacteria validation movies, Causilo scorer (Sec. S1.9). TabulaTrack (solid), HOCT (dashed) and Trackastra with Attrackt^81^ (dash-dot, 20 cells per round, up to 340), one colour per suggestion strategy. (a) AOGM against annotated links, the first 25 in the inset. (b) Reduction of AOGM from each method’s own start. (c) Links needed for a 40% reduction against AOGM after 400 links, with the Pareto-dominated region (grey). For reference, TabulaTrack with the full training context (dotted) and HOCT trained on full data (dashed). TabulaTrack is the mean of three seeds with the seed range (shade), HOCT one run. All strategies in Fig. S9.

**Fig. 6.**
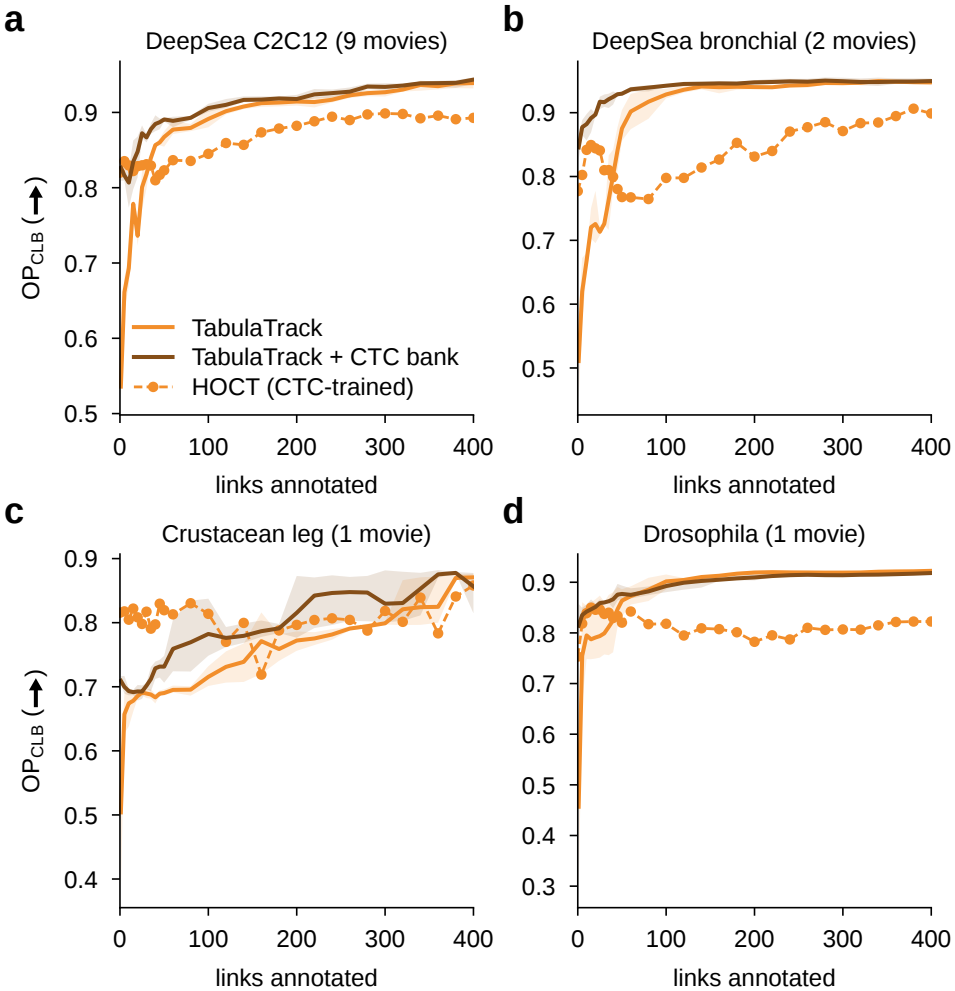
De-novo tracking on unseen data. Same annotation protocol as Fig. 5, with TabPFN-3.5 and the CTC settings, and with rounds of 5 links up to 50 and of 20 links after that. Both methods suggest links by uncertainty and consider only links between consecutive frames, and HOCT starts from its model trained on the CTC. (a, b) Phase-contrast movies of C2C12 myoblasts and bronchial epithelial cells.^90^ (c) Light-sheet movie of a regenerating crustacean leg.^91^ (d) The first 30 frames of a *Drosophila* embryo.^92^ Lines show OP_CLB_ (higher is better), mean over the movies of each dataset, and TabulaTrack starting from a bank of about 230 annotated links from the CTC training movies (dark line). TabulaTrack is the mean of three seeds with the seed range (shade), HOCT one run. All strategies in Table S11.

Which links are suggested matters as well. A good strategy improves quickly with the first links and ends low after many; one that is worse on both counts than another is Pareto-dominated (grey in Fig. 5c). Of 24 strategies, based on the score of a single link, its neighbourhood^45, 75, 76, 81^ or the coverage of the feature space (Fig. S9), the parent margin, which asks about the target whose best candidate source scores barely higher than the runner-up, lies on the front of the fast ones (27 links for a 40% reduction). Strategies that solve the ILP eight more times per round, such as flip rate (30 links), do as well or slightly better but are 3 to 6× slower. We therefore use the parent margin; it also helps HOCT (Table 2). Uncertainty sampling, the strategy of Bragantini et al.,^24^ starts best but stalls, and after 400 links it is worse than random. The strategy was chosen on these validation movies. An annotator who labels only the wrong links lowers the error faster (Table S10), but every label then costs a search through the whole movie.

We repeat the experiment on four public datasets that HOCT has not been trained on (Figs. S2 and 6): 9 movies of C2C12 myoblasts and 2 of bronchial epithelial cells from DeepSea,^90^ one 3D movie of a regenerating crustacean leg,^91^ and the first 30 frames of a 3D *Drosophila* embryo.^92^ Both methods link consecutive frames only, because HOCT’s fine-tuned scores break down on links that skip frames (Sec. S1.9), and we report OP_CLB_. On three of the four datasets, TabulaTrack improves faster and ends higher. HOCT starts from its CTC training (0.82, 0.78, 0.82 and 0.75) and gains little (0.89, 0.90, 0.86 and 0.82 after 400 links). TabulaTrack starts from a single link (0.46 to 0.54), passes it after about 50 links on the C2C12, bronchial and *Drosophila* movies, and ends higher on all four (0.94, 0.95, 0.87 and 0.92). Started instead from a bank of about 230 annotated links from the CTC training movies, it matches or exceeds HOCT’s start on these three (0.83, 0.85 and 0.81) and stays above it at every number of links (Table S11). The crustacean leg is the exception: HOCT’s CTC model already tracks it well (0.82), the bank lifts TabulaTrack only from 0.50 to 0.71, and HOCT stays ahead until about 300 links, after which both reach about 0.86. Here uncertainty sampling is the best fast strategy for both methods, and parent margin ends 0.03 to 0.15 lower for TabulaTrack (up to 0.05 for HOCT; Table S11): where cells appear or enter the view, many targets with a close runner-up have no true source, and the question is wasted.

### 4.6 TabPFN embeddings of the links

TabPFN also represents every candidate link by a vector, the input of its classification head. In a UMAP of these embeddings, true links, false candidates and the links of dividing cells occupy separate regions, and the links TabulaTrack gets wrong lie where they meet (Fig. 7), whereas in the raw features the classes overlap (Fig. S10). Suggesting the links whose neighbours in the embedding disagree on the ILP decision matches the parent margin within the seed range over the first 100 links but does not overtake it (Fig. S11).

**Fig. 7.**
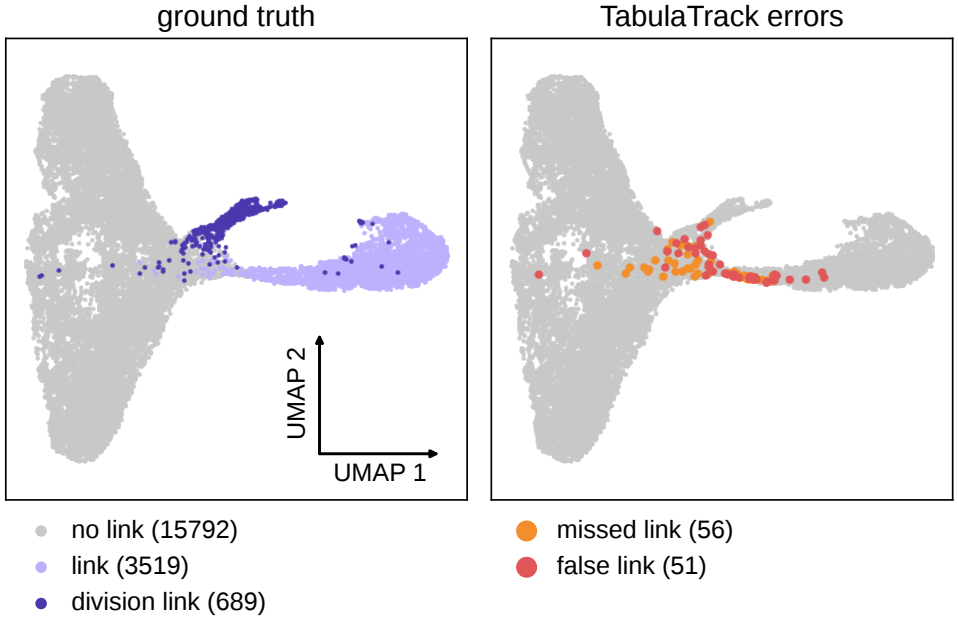
TabPFN embeddings of the candidate links. UMAP of the embedding that TabPFN-3.5 computes for each candidate link of Fluo-N3DH-CE/01 before its classification head, with the other movie of the dataset as context. (a) Ground truth (no link, link, and link of a dividing cell). (b) Links that TabulaTrack misses or adds. The 20,000 links are every division and error link and a random sample of the rest. Context draw and UMAP use seed 0. More movies and the raw features in Fig. S10.

## 5 Conclusion

TabulaTrack shows that the linking step of cell tracking can be solved without training on tracking data. A pretrained tabular foundation model, given a few hundred labelled links as context, ranks third on the hidden test set of the CTC, within 0.014 OP_CLB_ of the best trained method. Choosing the context takes the place of task-specific training, and a division classifier and a score normalization turn the link scores into lineages. The pipeline runs with every tabular foundation model tested, so it stands to improve as these models do, and its link probabilities are calibrated, so they can point an annotator to the likely errors. TabulaTrack can track new data interactively, from a single annotated link: on the bacteria, 34 annotated links halve its error, against 134 for fine-tuned HOCT, and on three of four other public datasets it passes HOCT after about 50 links.

### Limitations

TabulaTrack scores every link from the features of its two detections and does not see the motion of a cell over several frames or of its neighbours. Here, trained methods that attend over the candidate graph still lead: in the biological measure on the CTC, and on dense bacteria colonies with their full training set (Table S12 and Fig. S12). Some labelled links of the same kind of data are needed, and the best scorer and suggestion strategy depend on the data.

## Data availability

All datasets are public. The 16 datasets of the Cell Tracking Challenge^5, 6^ are available at celltrackingchallenge.net/datasets. The *E. coli* movies^89^ were used as in the bacteria benchmark of Trackastra.^23^ The DeepSea movies are those of Zargari et al.,^90^ the crustacean leg from doi.org/10.5281/zenodo.15181497^91^ and the *Drosophila* embryo from doi.org/10.5281/zenodo.8032735.^92^

## Code availability

TabulaTrack is available at github.com/royerlab/tabulatrack under the BSD 3-Clause licence, archived at doi.org/10.5281/zenodo.25227887, and installable from PyPI (`pip install tabulatrack`). The TabPFN-3.5 weights are distributed by Prior Labs under their own licence.

## Video availability

The supplementary videos (Videos S1 to S3) are available at doi.org/10.5281/zenodo.25105655 under the CC BY-NC 4.0 licence.

## Acknowledgements

We thank the organizers and data providers of the Cell Tracking Challenge and the authors of the other datasets for making their data public, and the Biohub scientific computing team for the HPC cluster. This work was supported by Biohub, San Francisco.

## Author contributions

T.A.P.M.H., J.B. and L.A.R. conceived the project. T.A.P.M.H. developed the method, wrote the software, performed the experiments and wrote the manuscript. J.B. provided input on the experiments. L.A.R. supervised the project. All authors edited and approved the manuscript.

## Supplementary Material

### S1 Method details

Tables S1 and S2 list the datasets, with example frames in Figs. S1 and S2; Videos S1 and S2 play the same movies over time.

**Table S1.**
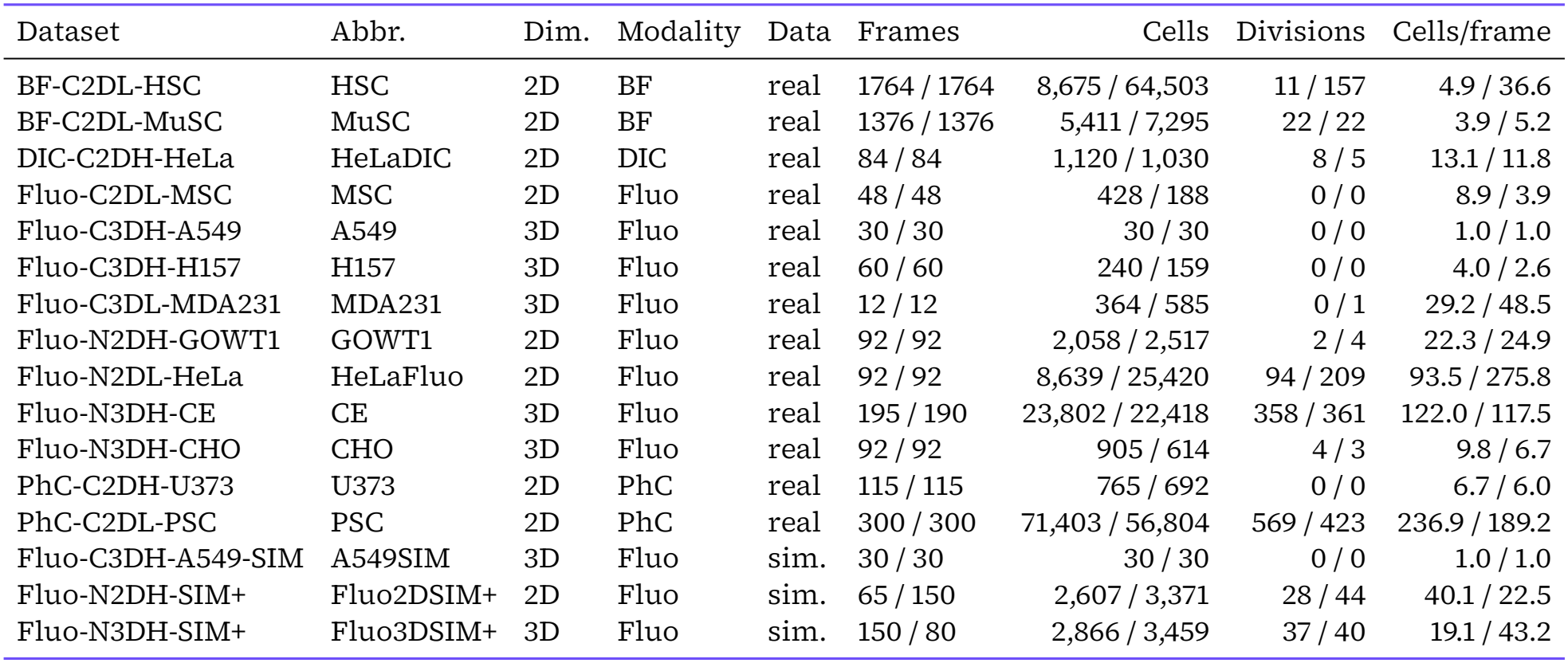
CTC datasets. The 16 datasets of the Cell Linking Benchmark, training movies 01 / 02. Cells are annotated detections, and cells per frame their mean. Modalities are brightfield (BF), differential interference contrast (DIC), phase contrast (PhC) and fluorescence (Fluo). Example frames in Fig. S1.

| Dataset | Abbr. | Dim. | Modality | Data | Frames | Cells | Divisions | Cells/frame |
|---|---|---|---|---|---|---|---|---|
| BF-C2DL-HSC | HSC | 2D | BF | real | 1764 / 1764 | 8,675 / 64,503 | 11 / 157 | 4.9 / 36.6 |
| BF-C2DL-MuSC | MuSC | 2D | BF | real | 1376 / 1376 | 5,411 / 7,295 | 22 / 22 | 3.9 / 5.2 |
| DIC-C2DH-HeLa | HeLaDIC | 2D | DIC | real | 84 / 84 | 1,120 / 1,030 | 8 / 5 | 13.1 / 11.8 |
| Fluo-C2DL-MSC | MSC | 2D | Fluo | real | 48 / 48 | 428 / 188 | 0 / 0 | 8.9 / 3.9 |
| Fluo-C3DH-A549 | A549 | 3D | Fluo | real | 30 / 30 | 30 / 30 | 0 / 0 | 1.0 / 1.0 |
| Fluo-C3DH-H157 | H157 | 3D | Fluo | real | 60 / 60 | 240 / 159 | 0 / 0 | 4.0 / 2.6 |
| Fluo-C3DL-MDA231 | MDA231 | 3D | Fluo | real | 12 / 12 | 364 / 585 | 0 / 1 | 29.2 / 48.5 |
| Fluo-N2DH-GOWT1 | GOWT1 | 2D | Fluo | real | 92 / 92 | 2,058 / 2,517 | 2 / 4 | 22.3 / 24.9 |
| Fluo-N2DL-HeLa | HeLaFluo | 2D | Fluo | real | 92 / 92 | 8,639 / 25,420 | 94 / 209 | 93.5 / 275.8 |
| Fluo-N3DH-CE | CE | 3D | Fluo | real | 195 / 190 | 23,802 / 22,418 | 358 / 361 | 122.0 / 117.5 |
| Fluo-N3DH-CHO | CHO | 3D | Fluo | real | 92 / 92 | 905 / 614 | 4 / 3 | 9.8 / 6.7 |
| PhC-C2DH-U373 | U373 | 2D | PhC | real | 115 / 115 | 765 / 692 | 0 / 0 | 6.7 / 6.0 |
| PhC-C2DL-PSC | PSC | 2D | PhC | real | 300 / 300 | 71,403 / 56,804 | 569 / 423 | 236.9 / 189.2 |
| Fluo-C3DH-A549-SIM | A549SIM | 3D | Fluo | sim. | 30 / 30 | 30 / 30 | 0 / 0 | 1.0 / 1.0 |
| Fluo-N2DH-SIM+ | Fluo2DSIM+ | 2D | Fluo | sim. | 65 / 150 | 2,607 / 3,371 | 28 / 44 | 40.1 / 22.5 |
| Fluo-N3DH-SIM+ | Fluo3DSIM+ | 3D | Fluo | sim. | 150 / 80 | 2,866 / 3,459 | 37 / 40 | 19.1 / 43.2 |

**Table S2.** Bacteria movies,^89^ with the split of Gallusser and Weigert.^23^ Example frames in Fig. S2.

| Gene | Movie | Split | Frames | Cells | Div. | Cells/fr. |
|---|---|---|---|---|---|---|
| cib | 140409-03 | train | 84 | 3,434 | 240 | 40.9 |
| cib | 140415-08 | train | 69 | 1,798 | 123 | 26.1 |
| metA | 150317-07 | train | 34 | 1,326 | 189 | 39.0 |
| metA | 150318-06 | train | 24 | 1,709 | 334 | 71.2 |
| metA | 150331-12 | train | 70 | 3,945 | 303 | 56.4 |
| metA | 151222-10 | train | 54 | 4,131 | 384 | 76.5 |
| metA | 151222-11 | train | 50 | 4,758 | 458 | 95.2 |
| pheA | 150324-03 | train | 77 | 4,114 | 210 | 53.4 |
| pheA | 150324-05 | train | 69 | 4,760 | 335 | 69.0 |
| pheA | 150325-04 | train | 70 | 2,480 | 178 | 35.4 |
| pheA | 160112-04 | train | 58 | 1,816 | 170 | 31.3 |
| recA | 151027-05 | train | 20 | 630 | 133 | 31.5 |
| recA | 151027-06 | train | 21 | 965 | 232 | 46.0 |
| recA | 151028-01 | train | 19 | 614 | 127 | 32.3 |
| recA | 151029-05 | train | 23 | 855 | 188 | 37.2 |
| recA | 151029-11 | train | 24 | 1,204 | 254 | 50.2 |
| rpsM | 151029_E1-6 | train | 51 | 2,429 | 234 | 47.6 |
| rpsM | 151101_E2-1 | train | 55 | 1,619 | 149 | 29.4 |
| rpsM | 151101_E2-2 | train | 55 | 1,707 | 143 | 31.0 |
| rpsM | 151101_E3-11 | train | 55 | 1,511 | 128 | 27.5 |
| rpsM | 151101_E4-12 | train | 63 | 2,202 | 214 | 35.0 |
| trpL | 150303-01 | train | 76 | 938 | 66 | 12.3 |
| recA | 151031-03 | val. | 23 | 417 | 91 | 18.1 |
| trpL | 150428-08 | val. | 62 | 2,599 | 227 | 41.9 |
| trpL | 151021-11 | val. | 56 | 3,595 | 304 | 64.2 |
| pheA | 160112-06 | test | 55 | 1,633 | 141 | 29.7 |
| rpsM | 151029_E1-1 | test | 53 | 3,519 | 356 | 66.4 |
| rpsM | 151029_E1-5 | test | 53 | 2,868 | 255 | 54.1 |
| rpsM | 151101_E3-12 | test | 55 | 2,526 | 245 | 45.9 |
| trpL | 150309-04 | test | 92 | 6,387 | 351 | 69.4 |
| trpL | 150310-11 | test | 29 | 550 | 74 | 19.0 |

**Fig. S1.**
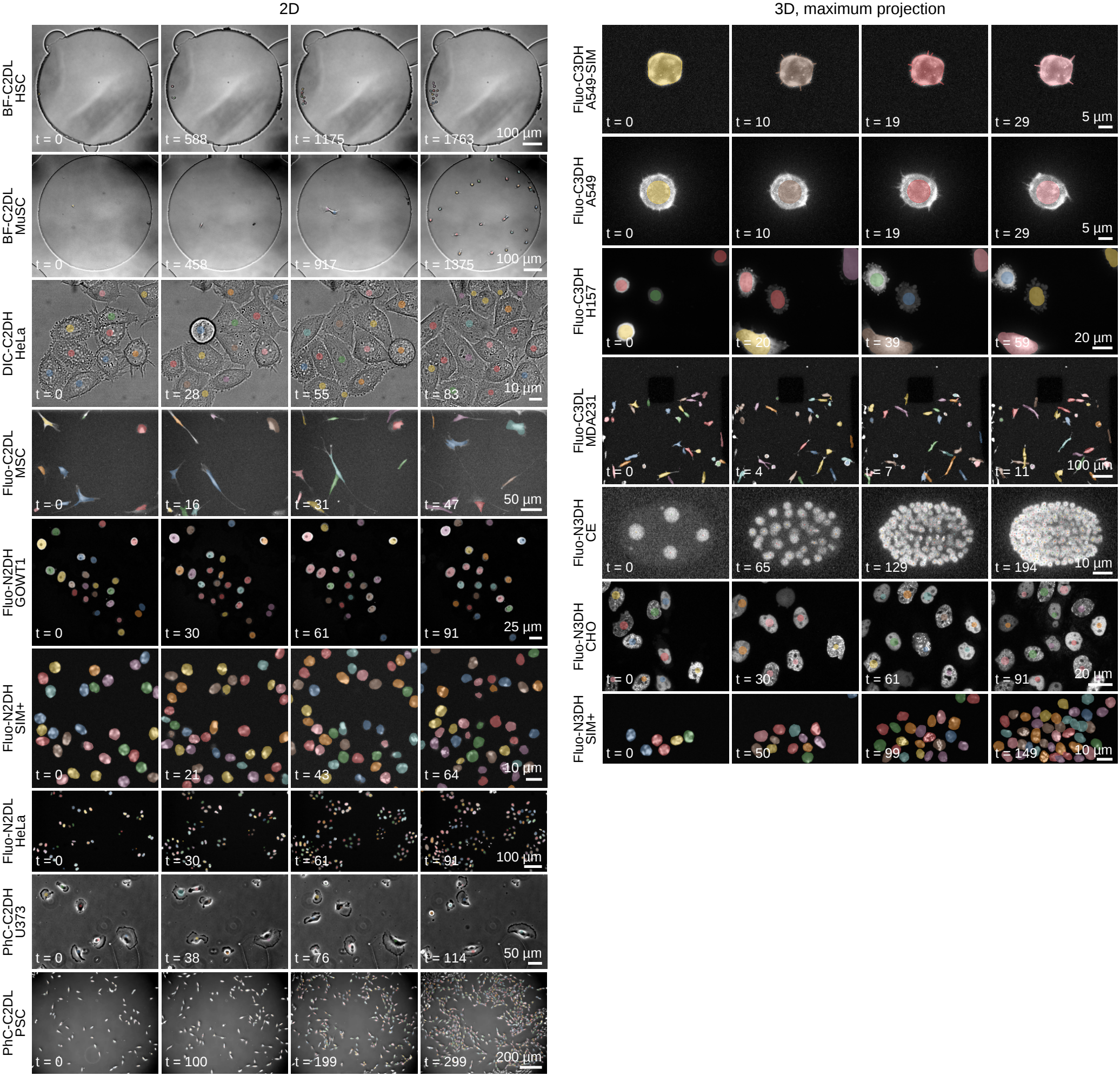
The 16 CTC datasets.^5, 6^. Each row shows one dataset (training movie 01) at four frames, 0, 33, 66 and 100% of the annotated range (frame index *t*), with 2D on the left and 3D on the right as maximum projections over *z*. Colours show the detections that TabulaTrack links, the ground-truth markers of the CTC, which cover the whole cell on some datasets and only part of the nucleus on others (*e*.*g*. BF-C2DL-HSC, Fluo-N3DH-CE, PhC-C2DL-PSC). Colours are random per detection and do not follow a cell over time. Full field of view; contrast stretched per frame (1st to 99.5th percentile). Scale bars from the pixel sizes of the CTC. Movie version in Video S1.

**Fig. S2.**
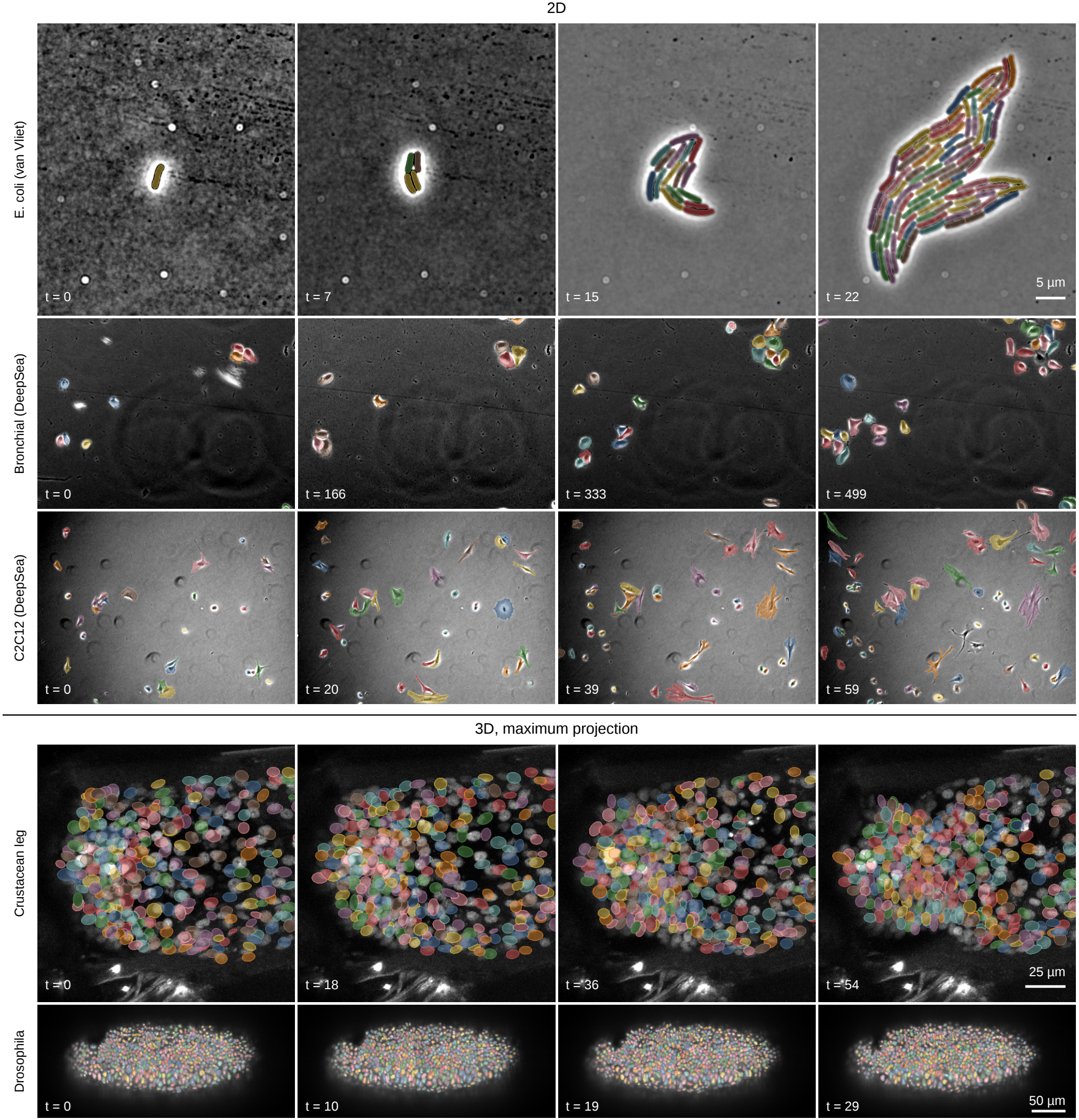
The bacteria and the four datasets of Fig. 6. Same layout as Fig. S1, one movie per dataset, namely recA/151031-03, a validation movie of the bacteria;^89^ DeepSea C2C12 myoblasts and bronchial epithelial cells, training set 1;^90^ crustacean leg, the 55 annotated frames;^91^ *Drosophila* embryo, the first 30 frames, as tracked in Fig. 6.^92^ Colours show the ground-truth detections that TabulaTrack links. Scale bars from the published pixel sizes (0.31 µm for the crustacean leg, 0.52 µm for *Drosophila*) and, for the bacteria, 0.065 µm derived from the 100× objective and 6.5 µm camera pixels of van Vliet et al.;^89^ none for DeepSea, whose pixel size is not published. Movie version in Video S2.

This section gives every value the pipeline depends on. All of them are fixed in one configuration object of our code, and the same values are used on all 16 CTC datasets; the bacteria benchmark differs in four places, listed in Sec. S1.7, besides its candidate graphs (*k* = 20).

#### S1.1 Detections and rows

Candidate graphs are built with the graph construction of Bragantini et al.^24^ Each detection is connected to its *k* nearest detections in the previous frame within a distance of 300 in image coordinates (pixels, and slices along *z*, without the voxel size; only the graph of the crustacean leg in Fig. 6 uses its voxel size to choose the neighbours), with *k* = 5 on the CTC, except *k* = 3 on Fluo-N2DH-GOWT1 and Fluo-N3DH-CHO, and *k* = 20 on the bacteria. Each detection is described by 19 numbers: its frame index, its position (*z, y, x*), its equivalent diameter, the minimum, maximum, mean and standard deviation of its intensity, the nine components of its inertia tensor and its distance to the image border. For a link (*u, v*), the edge features **e**_*uv*_ of Eq. (1) concatenate the 19 numbers of the source, the 19 of the target, their difference **x**_*u*_ − **x**_*v*_, and five geometric columns. With *δ*_*uv*_ the displacement between the two positions, ‖*δ*_*uv*_‖ its Euclidean length, |*δ*_*uv,z*_| the absolute value of its *z* component and *D*_*u*_ the diameter of detection *u*, these are

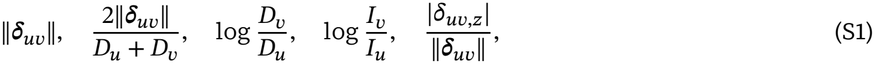

where *I* is the mean intensity; the last column, the fraction of the displacement along *z*, is zero for 2D data. The only normalization is of the absolute position: the median (*y, x*) of all detections of a movie is subtracted from the (*y, x*) of its sources and targets, so that a context movie and the tracked movie cover the same range even when their cells are in different parts of the image. Differences, sizes and intensities are not normalized.

##### Stage-shift correction

The translation between frames *t* and *t* + 1 is the shift that minimizes the mean distance from the detections of frame *t* + 1 to their nearest detection in frame *t* (on 200 to 400 detections, subsampled evenly). We search a grid with 4 px steps over a window of three cell spacings in each direction, where the spacing is the median distance between a detection and its nearest neighbour in the same frame, and then refine with 1 px steps around the best point. Frames with a single detection are registered too. The shift is subtracted from the (*y, x*) position of every target before the row is built. It uses no labels and is applied to every movie. On the CTC, where stages barely drift, it changes almost nothing (0.07 × 10^−3^ OP_CLB_); on the bacteria, switching it off adds 67 AOGM per movie (Fig. S3).

#### S1.2 Context

For each link of the context movie we know whether it belongs to the ground truth. A true link is *non-nearest* when another candidate into the same target is closer to it than its true source. One context draw contains:

1. 500 true links that are not part of a division, sampled uniformly;
2. the links of every division of the context movie;
3. 30% of the non-nearest true links, at most 500;
4. the other candidates into the same target, labelled negative: up to four for each link of parts 1–2, and all of them for each link of part 3. On the CTC, the limit of four never binds and the two rules coincide; on the bacteria (candidate graphs with *k* = 20), the 500 links of part 3 bring about 18 negatives each (Table S3).

Expressing part 3 as a fraction rather than as a count keeps the context balanced across movies whose rate of non-nearest links ranges from 0% to 4.5%. Part 1 holds 500 links because much smaller and much larger contexts track worse: 100 links add 6.8 AOGM per bacteria movie, 4000 links lower OP_CLB_ by 0.0044 on the CTC, and the scoring time grows with the size of the context, by 2.2 times from 500 to 4000 links on the bacteria (Fig. S5). These links are drawn at random rather than selected: for tabular foundation models, choosing the context by clustering or coverage is rarely better than a random sample of the same size.^93, 94^ What the model lacks in a random sample are the hard cases, and parts 2–4 add them explicitly. Table S3 lists the resulting composition for every movie. The model is conditioned on the draw and predicts every candidate of the movie to track. We repeat this for three independent draws and average the three probabilities per link. On the CTC, the context of movie 01 is movie 02 of the same dataset, and the reverse; for the hidden test movies it is both training movies (Sec. 4.1).

**Table S3.** Context composition on the CTC and the bacteria. Rows of one context draw (seed 0), per part, (i) uniform true links, (ii) division links (those whose daughters are among the one-frame candidates, so fewer than twice the divisions of Table S1, except on PhC-C2DL-PSC, where the ground truth has 22 divisions into three or four cells; on Fluo-N2DH-GOWT1 and Fluo-N3DH-CHO, with *k* = 3, almost none are, which is why the division head is off there), (iii) non-nearest true links, and (iv) the negatives added with them. On the CTC, the context used to track movie 01 / 02 is built from movie 02 / 01; part (i) holds fewer than 500 links where that movie has fewer true links outside divisions (*e*.*g*. Fluo-C3DH-A549). On the bacteria, the context is the pool of the 22 training movies, used for every validation and test movie. The division head has its own context of sibling pairs (Sec. S1.4): one positive per division with two candidate daughters and up to four negatives per positive; it is not fitted with fewer than five positives. Simulated datasets are marked ^†^.

|  | Link model |  |  |  |  | Division head |  |
| Dataset | Uniform | Divisions | Non-nearest | Negatives | Total | Positives | Negatives |
|---|---|---|---|---|---|---|---|
| BF-C2DL-HSC | 500 / 500 | 312 / 22 | 203 / 29 | 4,026 / 1,868 | 5,041 / 2,419 | 156 / 11 | 624 / 44 |
| BF-C2DL-MuSC | 500 / 500 | 44 / 44 | 50 / 57 | 1,576 / 1,620 | 2,170 / 2,221 | 22 / 22 | 88 / 88 |
| DIC-C2DH-HeLa | 500 / 500 | 10 / 16 | 0 / 0 | 2,006 / 2,064 | 2,516 / 2,580 | 5 / 8 | 20 / 32 |
| Fluo-C2DL-MSC | 178 / 411 | 0 / 0 | 1 / 0 | 127 / 677 | 306 / 1,088 | 0 / 0 | 0 / 0 |
| Fluo-C3DH-A549 | 29 / 29 | 0 / 0 | 0 / 0 | 0 / 0 | 29 / 29 | 0 / 0 | 0 / 0 |
| Fluo-C3DH-H157 | 142 / 236 | 0 / 0 | 0 / 0 | 90 / 118 | 232 / 354 | 0 / 0 | 0 / 0 |
| Fluo-C3DL-MDA231 | 500 / 315 | 2 / 0 | 3 / 2 | 2,020 / 1,268 | 2,525 / 1,585 | 1 / 0 | 4 / 0 |
| Fluo-N2DH-GOWT1 | 500 / 500 | 0 / 2 | 0 / 1 | 1,000 / 949 | 1,500 / 1,452 | 0 / 0 | 0 / 0 |
| Fluo-N2DL-HeLa | 500 / 500 | 417 / 188 | 24 / 5 | 3,764 / 2,772 | 4,705 / 3,465 | 207 / 94 | 828 / 376 |
| Fluo-N3DH-CE | 500 / 500 | 688 / 689 | 284 / 266 | 5,869 / 5,813 | 7,341 / 7,268 | 332 / 332 | 1,328 / 1,328 |
| Fluo-N3DH-CHO | 500 / 500 | 0 / 0 | 0 / 0 | 998 / 1,000 | 1,498 / 1,500 | 0 / 0 | 0 / 0 |
| PhC-C2DH-U373 | 500 / 500 | 0 / 0 | 2 / 0 | 904 / 1,441 | 1,406 / 1,941 | 0 / 0 | 0 / 0 |
| PhC-C2DL-PSC | 500 / 500 | 857 / 1,142 | 44 / 54 | 5,604 / 6,784 | 7,005 / 8,480 | 412 / 552 | 1,648 / 2,208 |
| Fluo-C3DH-A549-SIM<sup>†</sup> | 29 / 29 | 0 / 0 | 0 / 0 | 0 / 0 | 29 / 29 | 0 / 0 | 0 / 0 |
| Fluo-N2DH-SIM+<sup>†</sup> | 500 / 500 | 88 / 56 | 0 / 0 | 2,228 / 2,224 | 2,816 / 2,780 | 44 / 28 | 176 / 112 |
| Fluo-N3DH-SIM+<sup>†</sup> | 500 / 500 | 80 / 74 | 0 / 0 | 2,320 / 2,288 | 2,900 / 2,862 | 40 / 37 | 160 / 148 |
| Bacteria (pool) | 500 | 9,576 | 500 | 49,161 | 59,737 | 4,785 | 19,140 |

#### S1.3 Scoring

On the CTC the scorer is TabPFN-3.5^61^ with its released classifier checkpoint, an ensemble of eight estimators, its own default softmax temperature of 1.0, and the class-balancing correction of its library enabled. The other tabular foundation models of Sec. 4.3 replace only this step. Each runs at its own default temperature with eight estimators (TabPFN-3.5-Fast at its default of four) and the same class-balancing correction. CatBoost,^31^ the one model that is not pretrained, is fitted anew on every context draw. On the bacteria benchmark the scorer is Causilo^68^ (Sec. S1.7). Table S4 lists every scorer with its package, settings and licence; models whose library has no class-balancing correction get the same correction from us, applied to their predicted probabilities.

#### S1.4 Division head

The head of Sec. 3.5 has its own context, built from the context movie. Every division with two candidate daughters gives one positive pair row **d**_*ab*_ (Eq. (5)). Every source with a single true target and at least one other candidate target gives a negative pair: the true link together with the link to the nearest competing target. Negatives are subsampled to four per positive, so the size of this context is set by the number of divisions in the context movie: from 25 to 2,760 rows on the CTC, against a few thousand for the link model. When fewer than five positives are available, every detection keeps the default division cost, without a fitted head. This is the case for 16 of the 32 CTC movies. At inference, the two links of a source with the highest normalized score 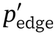 (Eq. (4)) are scored as a pair, and sources with fewer than two candidate targets are left untouched. The pair only sets the division cost of the source: the ILP chooses the two daughters from the link scores, and they need not be the pair that was scored. If a true daughter is not among the two, the head most likely returns a low *p*_div_ and the source keeps the default cost. Because the head is fitted with balanced classes rather than the true division rate, *p*_div_ is not calibrated. The threshold τ = 0.9 in Eq. (6) was chosen once, on the CTC training movies, where the tracking score changes by at most 0.0003 OP_CLB_ between 0.5 and 0.99 (Fig. S5).

**Table S4.**
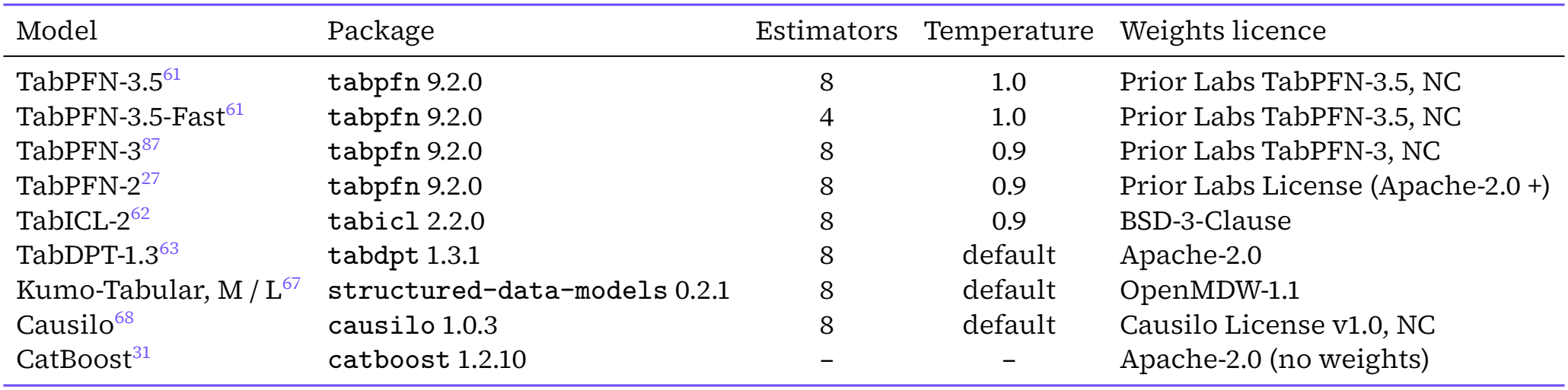
The scorers. Package version, ensemble size and softmax temperature as run (each model’s own default temperature), and the licence of the weights. NC stands for non-commercial; research use is allowed.

#### S1.5 Solver

We use the ILP of Bragantini et al.^24^ in its single-pass form, solved with Gurobi.^95^ Its inputs are the normalized scores 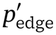 as link probabilities, the probability that a detection has no source, which sets its appearance cost, and the per-detection division costs of Eq. (6). The weights are given in Table S5. On the training movies of Fluo-C2DL-MSC, Fluo-C3DH-H157 and PhC-C2DH-U373, whose ground truth contains no divisions, the candidate graphs of Bragantini et al.^24^ forbid divisions, for HOCT and TabulaTrack alike; the graphs of the test submission do not.

**Table S5.** ILP weights. A link with normalized score 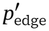 that spans Δ*t* frames costs 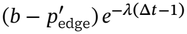, with *b* the edge bias and *λ* the temporal decay. Appearance, disappearance and division add a cost per track start, track end and division; the appearance cost is scaled by the probability that the detection has no source. The node weight is added per selected detection. The CTC weights are shared by all 16 datasets.

| Weight | CTC | Bacteria |
|---|---|---|
| Appearance | 0.5 | 2.0 |
| Disappearance | 0.25 | 0.25 |
| Division (*c*<sub>0</sub>) | 0.25 | 1.0 |
| Node | −10 | −10 |
| Temporal decay (*λ*) | 0.5 | 0.5 |
| Edge bias (*b*) | 0.5 | 0.5 |

#### S1.6 Post-processing

The repairs run in a fixed order, because the first rebuilds the solution from one-frame links only and would discard any two-frame bridge added before it.

##### Swap repair

We list every pair of sources *A, B* with selected targets *X, Y* such that *A → Y* and *B → X* are also candidates, and neither source divides. The swap is undone if four conditions hold: (i) the weaker of the two selected links has *p*_edge_ < 0.7, (ii) the stronger one has *p*_edge_ < 0.999, (iii) the selected pairing covers a larger total displacement than the alternative, and (iv) the weaker link of the alternative is stronger than the weaker selected link. Condition (i) carries most of the effect: there are few wrong swaps against many correct pairings (186 against 459,456 on the CTC), and without it the repair breaks more than it fixes. Within (i) and (ii), conditions (iii) and (iv) alone each fix about as many links as they break (75 against 87, and 78 against 73), but together they fix 57 and break 11, a precision of 0.84. Swaps are undone in order of improvement, with no detection used twice, in a single pass.

##### Weak links

Selected links with *p*_edge_ < 0.01 are removed, and their target starts a new track. Of the 23 such links on the CTC, 19 are wrong.

##### Gap closing (CTC only)

We take ℓ as the median length of the selected one-frame links of the movie, one typical step of a cell. A two-frame candidate from *u* in frame *t* − 1 to *v* in frame *t* + 1 is added when *u* has no selected target, *v* has no selected source, the nearest one-frame candidate source of *v* is at least 3ℓ away, and the link is at most 8ℓ long, that is, 4ℓ per frame. Candidates are added shortest first, using every detection at most once. The missing detection in frame *t* is then synthesized with the gap filling of Bragantini et al.,^24^ limited to gaps of one frame. The condition on the nearest source removes bridges where the ILP declined a nearby one-frame option, which are mostly wrong.

#### S1.7 Bacteria

The bacteria benchmark follows the split of Gallusser and Weigert:^23^ 22 training movies, 3 validation movies and 6 test movies. Every decision was made on the training and validation movies. The pipeline differs from the CTC in four places. First, the context is the pool of all 22 training movies rather than one movie, and the detections of each movie keep separate identifiers, so competing candidates are never grouped across movies. Second, the ILP uses a higher appearance and division cost (Table S5), since these cells divide far more often than CTC cells. Third, gap closing is off. Fourth, the scorer is Causilo^68^ rather than TabPFN-3.5, chosen by leave-one-out over the 22 training movies; it is also the best of the ten scorers on the validation movies (Fig. S4b).

#### S1.8 Evaluation

CTC scores are computed with the official measures.^5, 6^ We report OP_CLB_ (higher is better), the mean of the linking accuracy (LNK) and the biological measure (BIO), where BIO is itself the mean of four measures: complete tracks (CT), track fractions (TF), branching correctness (BC(0)) and cell-cycle accuracy (CCA); BC(0) and CCA only enter for datasets with divisions.

Bacteria are scored with the Acyclic Oriented Graph Matching measure (AOGM),^96^ the weighted number of graph operations needed to turn the result into the ground truth (lower is better). All methods link the same detections, so only edge operations occur, with the standard weights: AOGM = 1.5 *E*_*A*_ + *E*_*D*_ + *E*_*C*_, where *E*_*A*_ counts missing edges to add, *E*_*D*_ wrong edges to delete and *E*_*C*_ edges whose semantics (link or division) must change. We split it into an addition part AOGM-A = 1.5 *E*_*A*_ + *E*_*C*_ and a deletion part AOGM-D = *E*_*D*_, so that AOGM-A + AOGM-D = AOGM, and report the division F1 as the branching correctness BC(0).^6^

All methods are compared on the same candidate graphs, with the same gap filling on the CTC. The hidden-test submission to the CTC (Table 1, October 2026) used the pipeline before the per-movie centring of positions and the registration of sparse frames (Sec. S1.1) were added; on the training movies, the two versions score 0.9224 ± 0.0003 and 0.9219 ± 0.0004 OP_CLB_. All other results use the current pipeline.

#### S1.9 De-novo protocol

##### Protocol

The experiment follows the incremental correction of Bragantini et al.^24^ on the three bacteria validation movies (recA/151031-03, trpL/150428-08, trpL/151021-11). Each movie runs its own loop of 400 annotations. One annotation is one candidate link that a simulated annotator labels as true or false from the ground truth. When a link is labelled true, the other candidates into the same target are labelled false as well, since a detection has at most one source; these implied negatives cost the annotator nothing. A false answer implies nothing. TabulaTrack starts from one true link, drawn at random from the links whose target has at least one other candidate, and the negatives it implies; the draw depends only on the seed, and every strategy starts from the same context. The first round adds 19 links, every later round 20, so that the evaluation points are 20, 40, …, 400 annotations. With *batch 5* (Table S10), the method rescores after every 5 annotations instead of 20.

##### One round

The context is exactly the set of labelled links of the movie itself: no training movies and no CTC data. Since nothing is sampled, each round conditions the scorer once on this context (Causilo, with the bacteria solver settings of Sec. S1.7), scores every candidate link, and solves the ILP once. The division head switches on once the annotations contain five divisions. Annotated links are not imposed on the ILP, which could overrule them; across all runs, it overrules at most one annotated link per run, so imposing them would change little. Video S3 shows such a loop interactively, in a napari widget. Every configuration runs with three seeds; the annotator is deterministic, and the spread comes from the start link and from random choices inside the strategies. All runs were made on one GPU per task of a compute cluster.

##### HOCT

HOCT starts from its model trained on the CTC, which never saw bacteria (1413 AOGM on average over the three movies, against 1418 reported in Bragantini et al.^24^). We rerun its fine-tuning as in its own evaluation, unchanged except for the link sampler: each round refits a logistic head on the frozen link embeddings, with a class-balanced loss and a consistency term towards the current ILP solution. We run it with its own uncertainty sampling and with our parent margin, flip rate and random plus implied negatives, 20 links per round. On the smallest movie (recA/151031-03), one round takes 1–4 s for TabulaTrack and about twice as long for HOCT (Table 2); on the two larger movies, where the ILP dominates, both take 10–16 s.

##### Trackastra with Attrackt

Bragantini et al.^24^ report results of Trackastra^23^ with its CTC weights and the Attrackt fine-tuning^81^ under a similar protocol, with three differences: the annotator labels 20 cells per round, chosen by Attrackt’s own confidence score, and gives their outgoing links; the model is fine-tuned with LoRA for about 50 minutes per round; and its links and AOGM come from its own candidate graph.

##### New datasets

The candidate graphs of the datasets of Fig. 6 also contain links that skip up to five frames, and HOCT normalizes its link scores separately for each frame gap. After its first refit on a few labels its scores are nearly uniform, and the normalization then makes the best candidate several frames back look as likely as the true parent in the previous frame: on these graphs its error rose 8 to 30× after the first labels, for every suggestion strategy. Both methods therefore use links between consecutive frames only (TabulaTrack without gap bridging), and the annotator answers in rounds of 5 links up to 50, then 20. The bank holds seven links and one division per CTC training movie, with the false links they imply; the user’s labels are added to it, and dropping one bank annotation for every new label instead gives nearly the same curves (Table S11). Parent margin wastes its questions on cells without a true parent: on the bronchial movies, after 100 questions the context held 2 to 15 true links with parent margin, against 53 to 57 with uncertainty sampling.

##### Suggestion strategies

Table S10 lists every strategy. Using *p*_edge_ (the raw score), 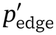 (the normalized score of Eq. (4)) and the current ILP solution, each strategy ranks the unlabelled links and takes the top of the ranking; a *balanced* version (bal.) takes half of each batch from the links the ILP selected and half from the rest, like the random sampling of Bragantini et al.^24^ *Errors only* uses the ground truth to pick the links the ILP got wrong; it is not a strategy a user could follow, but a lower bound for an annotator who proofreads. Two look-ahead strategies, which refit the scorer for both possible answers of a candidate link, were too slow to run on all movies and are not reported. LP-sensitivity ranking^78^ needs internals of the solver that are not exposed, and was not tested.

##### Embeddings

TabPFN represents every candidate link by a 1024-dimensional vector, the input of its classification head, computed from the link’s features and the labelled context; we average it over the eight members of the ensemble. Figures 7 and S10 show UMAPs^97^ of these embeddings with the context of the tracking pipeline (one draw of Sec. S1.2), for the links of one movie. Over all 32 CTC movies and the three bacteria validation movies, the 15 nearest UMAP neighbours of a link share its ground-truth class 92 to 100% of the time in the embedding, against 71 to 100% in a UMAP of the standardized raw features (higher in the embedding on 30 movies, equal on the other 5). Links of dividing cells cluster as well: on the 19 movies with at least 10 division links, division links are 18 to 850 times more frequent among the neighbours of a division link than among all links in the embedding, against 5 to 430 times in the raw features.

##### Suggestions from the TabPFN embedding

In de-novo tracking, the embedding is computed with the annotated links as context. Each round, a TabPFN-3.5 model is conditioned on the current annotations next to the scorer, which remains Causilo; every candidate link is embedded, and the embeddings are reduced to 50 dimensions by PCA and normalized to unit length. The unlabelled links in this space are ranked by five strategies (Table S10): the links whose nearest neighbours disagree on the ILP decision (*boundary*), uncertainty herding as above but on the embedding, the most uncertain links far from any annotated link, the most uncertain links in dense regions (*typical*), and the most uncertain link of each of 20 *k*-means clusters. A hybrid uses uncertainty herding on the embedding for the first 100 annotations and parent margin afterwards. With a single annotated link the embedding contains little information, so all of them pick the first round at random. Figure S11 compares them with the existing strategies.

### S2 Additional results

#### S2.1 Cell Tracking Challenge

**Table S6.** Cell Tracking Challenge, training movies, per dataset. Each movie is tracked with the other movie of its dataset as context; scores are means of the two movies. TabulaTrack uses the TabPFN-3.5 scorer, mean ± s.d. over three seeds. HOCT,^24^ mean of three runs. The better of the two at three decimals is in bold, simulated datasets are marked ^†^, and All is the mean over the 32 movies.

|  | OP<sub>CLB</sub> ↑ |  | LNK ↑ |  | BIO ↑ |  |
| Dataset | HOCT | TabulaTrack | HOCT | TabulaTrack | HOCT | TabulaTrack |
|---|---|---|---|---|---|---|
| BF-C2DL-HSC | **0.936** | 0.926 ± 0.002 | 0.998 | 0.998 ± 0.000 | **0.874** | 0.854 ± 0.005 |
| BF-C2DL-MuSC | **0.834** | 0.785 ± 0.003 | **0.975** | 0.966 ± 0.001 | **0.692** | 0.604 ± 0.007 |
| DIC-C2DH-HeLa | 0.901 | **0.909** ± 0.000 | 0.964 | **0.967** ± 0.000 | 0.837 | **0.852** ± 0.000 |
| Fluo-C2DL-MSC | 0.985 | **1.000** ± 0.000 | 0.996 | **1.000** ± 0.000 | 0.974 | **1.000** ± 0.000 |
| Fluo-C3DH-A549 | 1.000 | 1.000 ± 0.000 | 1.000 | 1.000 ± 0.000 | 1.000 | 1.000 ± 0.000 |
| Fluo-C3DH-H157 | **0.949** | 0.947 ± 0.000 | **0.977** | 0.972 ± 0.000 | 0.922 | 0.922 ± 0.000 |
| Fluo-C3DL-MDA231 | 0.839 | **0.850** ± 0.000 | 0.960 | **0.964** ± 0.000 | 0.719 | **0.736** ± 0.000 |
| Fluo-N2DH-GOWT1 | **0.737** | 0.736 ± 0.000 | 0.950 | **0.951** ± 0.000 | **0.524** | 0.521 ± 0.000 |
| Fluo-N2DL-HeLa | 0.956 | **0.960** ± 0.002 | 0.992 | 0.992 ± 0.000 | 0.921 | **0.927** ± 0.004 |
| Fluo-N3DH-CE | **0.941** | 0.937 ± 0.001 | 0.985 | **0.989** ± 0.000 | **0.898** | 0.886 ± 0.001 |
| Fluo-N3DH-CHO | 0.799 | **0.804** ± 0.000 | **0.992** | 0.989 ± 0.000 | 0.607 | **0.619** ± 0.000 |
| PhC-C2DH-U373 | 0.964 | 0.964 ± 0.000 | **0.989** | 0.986 ± 0.000 | 0.940 | **0.942** ± 0.000 |
| PhC-C2DL-PSC | 0.947 | **0.955** ± 0.001 | 0.992 | **0.994** ± 0.000 | 0.901 | **0.915** ± 0.001 |
| Fluo-C3DH-A549-SIM<sup>†</sup> | 1.000 | 1.000 ± 0.000 | 1.000 | 1.000 ± 0.000 | 1.000 | 1.000 ± 0.000 |
| Fluo-N2DH-SIM+<sup>†</sup> | 0.979 | **0.984** ± 0.002 | 0.998 | **0.999** ± 0.000 | 0.960 | **0.969** ± 0.003 |
| Fluo-N3DH-SIM+<sup>†</sup> | 0.986 | **0.993** ± 0.000 | 0.998 | **0.999** ± 0.000 | 0.974 | **0.987** ± 0.000 |
| All (32 movies) | 0.922 | 0.922 ± 0.000 | 0.985 | 0.985 ± 0.000 | **0.859** | 0.858 ± 0.001 |

#### S2.2 Ablation

**Fig. S3.**
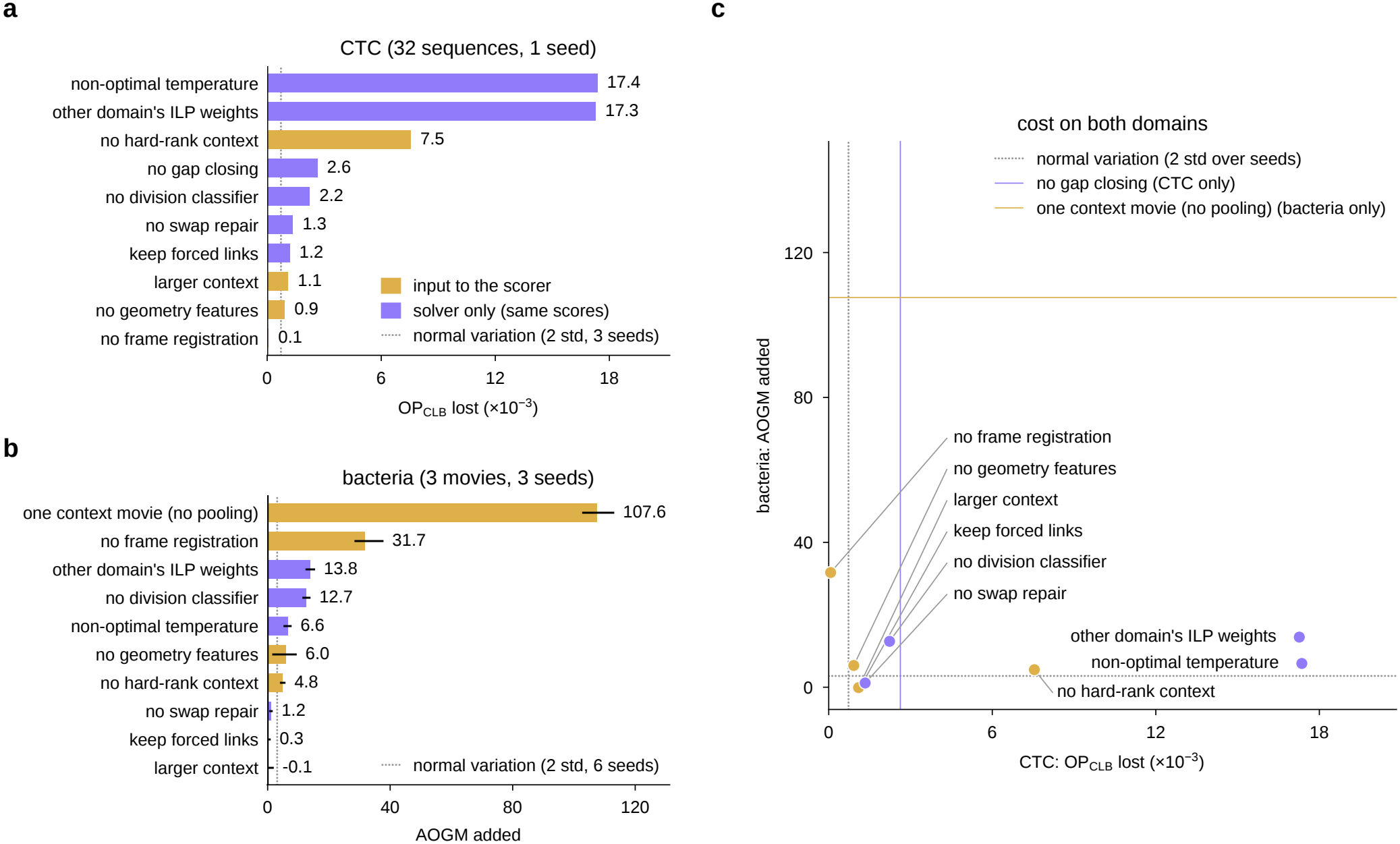
Ablation on both domains. One change at a time to the current pipeline, all others kept. (a) Loss in OP_CLB_ on the 32 CTC training movies with TabPFN-3.5. (b) AOGM added per movie on the 3 bacteria validation movies with Causilo, with the seed range (error bars). (c) The cost of each change on both domains; a change that exists on one domain only is drawn as a line (gap closing on the CTC, pooling the context on the bacteria). Changes to the input of the scorer (yellow) are rescored with the same seed, changes to the solver only (purple) are solved again from the same scores. Dotted lines show twice the standard deviation of the full pipeline over seeds (three on the CTC, six on the bacteria). The ablations use one seed on the CTC and three on the bacteria. Main-text version in Fig. 2.

#### S2.3 Tabular foundation models

**Fig. S4.**
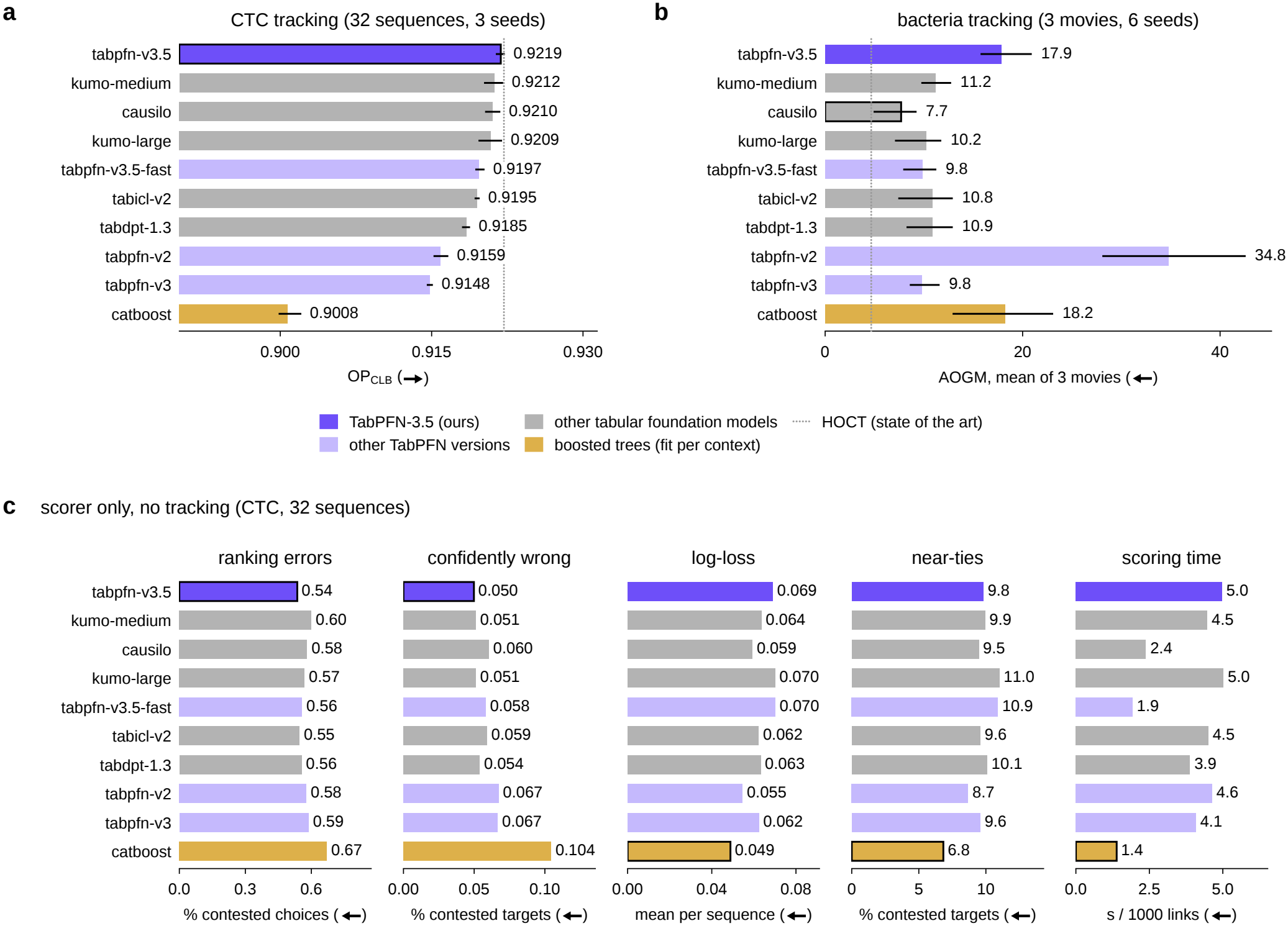
Tabular foundation models as link scorers, in detail. (a) CTC, 32 movies, and (b) bacteria, 3 validation movies, with the seed range (error bars) and HOCT (dotted). (c) Measures of the scorer alone, on the raw scores *p*_edge_ before normalization and solving, mean over movies and seeds. A target detection is *contested* if it has a true source and at least one other candidate source, so that the scorer has to choose. *Ranking errors* is the share of contested choices where the true candidate does not score highest, for a contested target among its candidate sources, and for a source with a true target among its candidate targets. *Confidently wrong* is the share of contested targets where a wrong source scores more than 0.5 above the true one. *Log-loss* is the binary cross-entropy of *p*_edge_ against the ground-truth label of each link. *Near-ties* is the share of contested targets where the true source does not lead its best rival by at least 0.5, so that the solver has to decide. *Scoring time* covers conditioning on the three context draws and scoring every candidate link, in seconds per 1000 candidate links of the tracked movie on one RTX 3090, without the ILP. Arrows point in the direction of better, and the best per panel is outlined. Seeds: three in (a), six in (b).

**Table S7.**
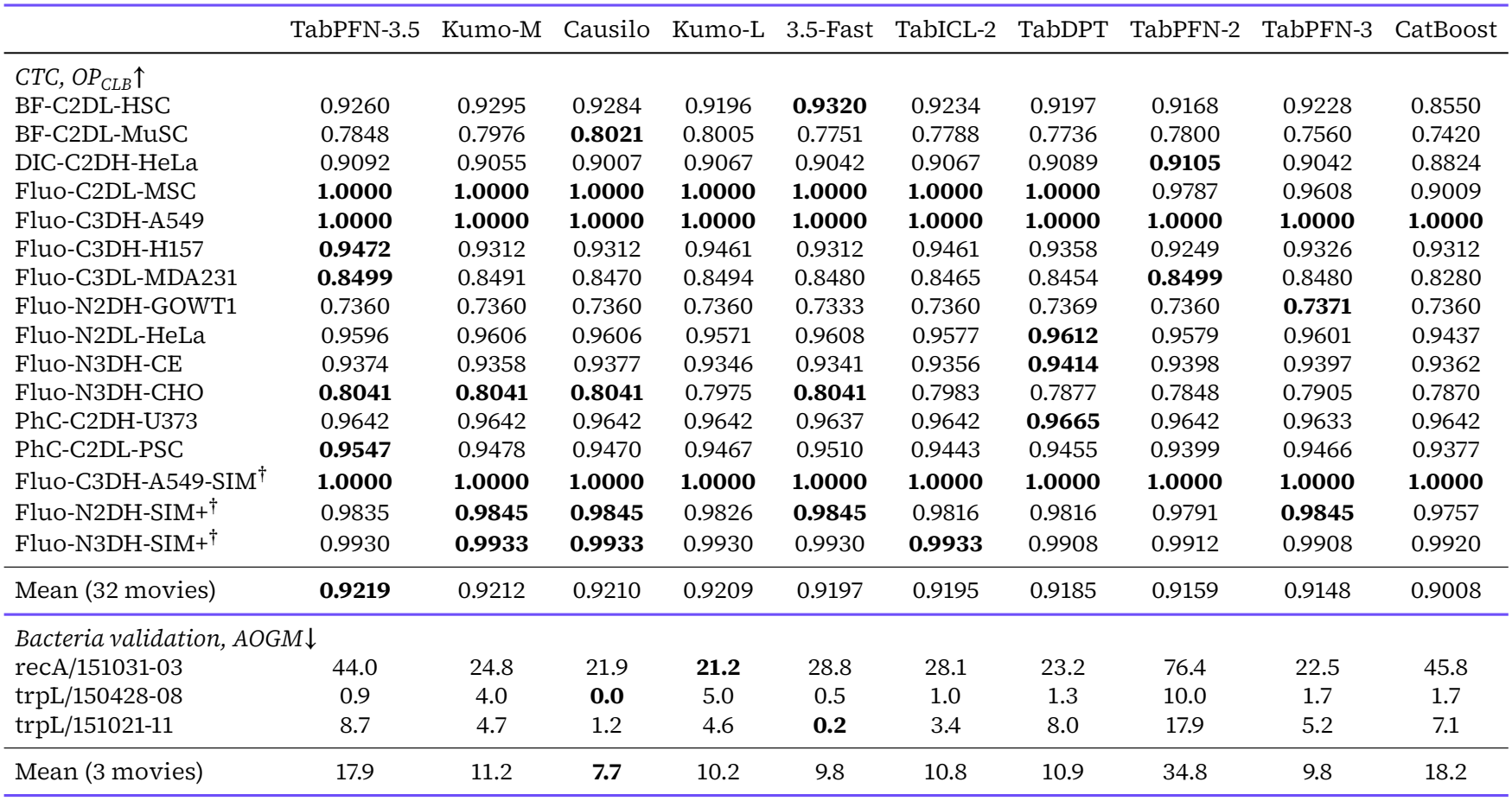
Every scorer, per dataset. OP_CLB_ on the CTC training movies (top), higher is better, mean over the two movies of a dataset and three seeds. AOGM on the bacteria validation movies (bottom), lower is better, mean over six seeds. Columns are ordered by the CTC mean, the best per row is in bold, and simulated datasets are marked ^†^. Same runs as Figs. 3 and S4.

#### S2.4 Sensitivity to the hard-coded values

Figure S5 varies one value of the pipeline at a time around its setting in Sec. S1 and keeps all others. The candidate graphs and the ILP weights are not varied, so that TabulaTrack and HOCT solve the same problem. Values that act after the scorer are solved again from the saved scores; the others are scored again.

Most values matter little. Four of the 13 values swept on the CTC never move OP_CLB_ by more than 0.001, about three standard deviations over seeds (0.00036): *τ*, the negatives of the division head, the orphan condition of gap closing and the number of estimators. The values that matter are those that switch a mechanism off or move it far from its setting. First, the temperature: *T* = 1 lowers OP_CLB_ by 0.040 on the CTC and adds 11.7 AOGM per bacteria movie, *T* = 2 still lowers it by 0.018 (0.017 with the one seed of Fig. 2) and adds 6.6, and from *T* = 3 to *T* = 8 the score is flat. Second, the composition of the context: without non-nearest links the CTC loses 0.008 and the bacteria gain 4.8 AOGM per movie, and with all of them the CTC loses 0.004; 100 uniform links add 6.8 AOGM per bacteria movie, and 4000 lower the CTC score by 0.0044 while the scoring time grows by 1.3 times on the CTC and 2.2 times on the bacteria. Third, the repairs: without the division head (*β* = 0), each bacteria movie gains 12.7 AOGM, the largest single effect on that domain, and without swap repair or gap closing the CTC loses 0.0025 and 0.0026 (0.0013 and 0.0026 with the one seed of Fig. 2).

On the CTC, a gap-closing length of 2*l* per frame instead of 4*l* (+0.0007 OP_CLB_) and *β* = 0.8 instead of 0.4 (+0.0008) track slightly better than our setting. We keep our setting, for three reasons. First, it was fixed before this sweep, and the best of about 60 alternatives measured on the same 32 movies overestimates the gain to expect on new movies. Second, each gain comes mostly from a single movie: Fluo-C3DH-H157/02 accounts for all of the first, and Fluo-N3DH-CE/02 for 60% of the second, while BF-C2DL-MuSC/01 loses 0.010. Third, *β* = 0.8 does not change the bacteria, where gap closing is off.

**Fig. S5.**
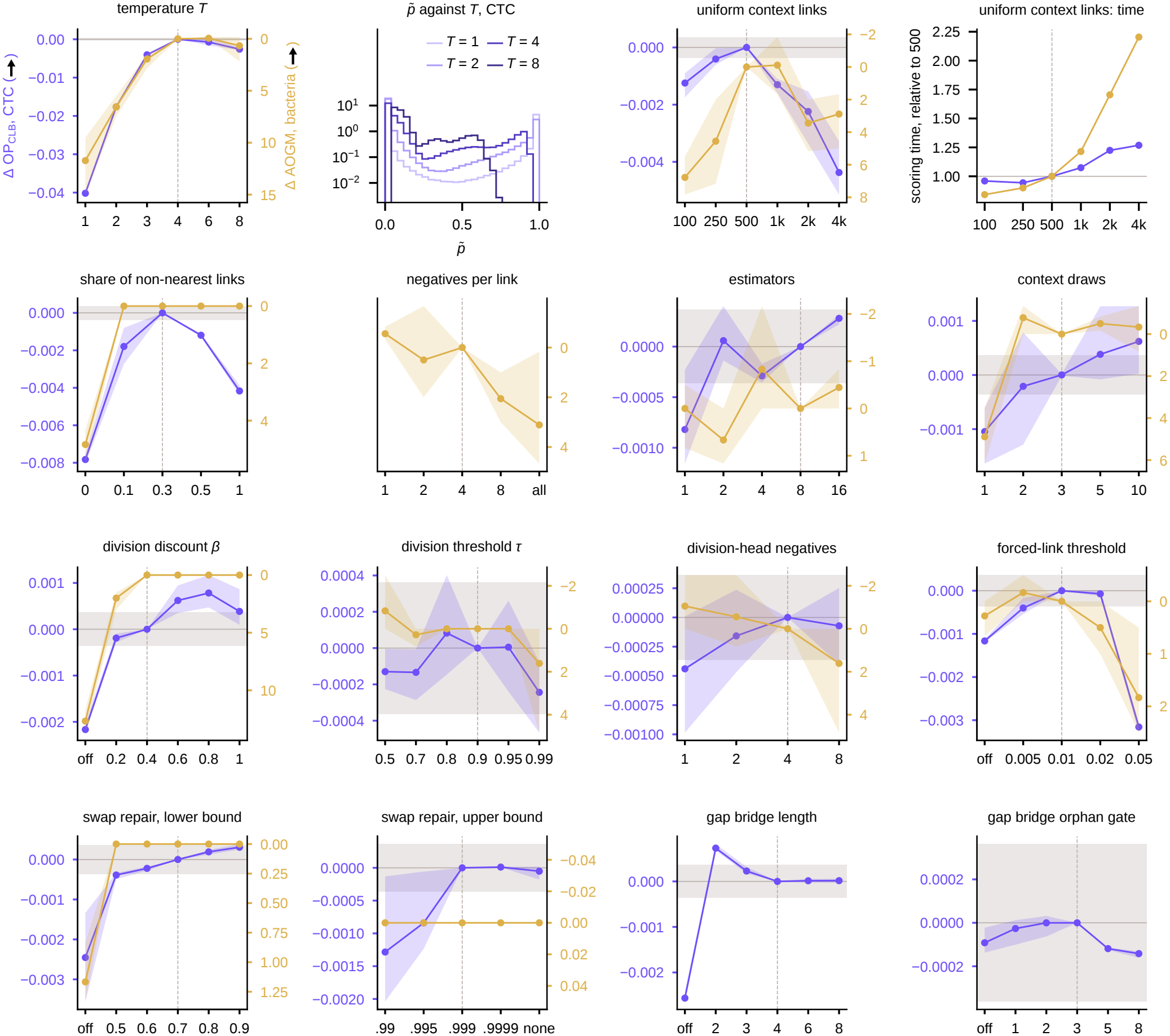
Sensitivity to the hard-coded values. Each panel varies one value around our setting (dashed line), all other values kept. The change in OP_CLB_ (purple, left axis) is the mean over the 32 CTC training movies, the change in AOGM per movie (yellow, right axis) the mean over the 3 bacteria validation movies, inverted so that up is better on both. The grey band is one standard deviation of our pipeline over seeds on the CTC (0.00036, and 2.1 AOGM per movie on the bacteria). Values that act on the scorer are compared with our setting scored again in the same run. The second panel of the top row shows the distribution of 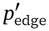 (Eq. (4)) over the candidates of every target with at least two candidate sources on the CTC (one seed) for four temperatures. The top right panel shows scoring time against the number of uniform context links, relative to 500 links on the same movie, seed and GPU (median). Gap closing is off on the bacteria, and on the CTC the limit on negatives per link is never reached. “off” means the mechanism is switched off, “none” no upper bound. Lines show the mean over three seeds, with the seed range (shade).

#### S2.5 Calibration

**Fig. S6.**
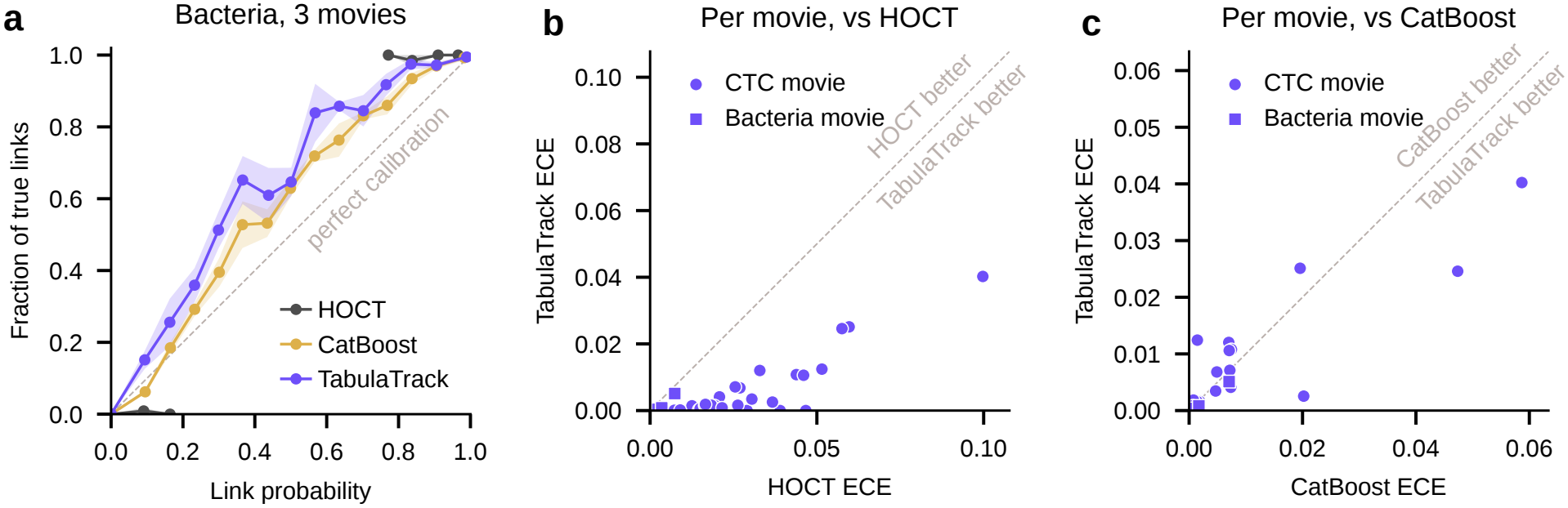
Calibration on the bacteria and per movie, every candidate link, before the ILP. (a) Reliability diagram of the 3 bacteria validation movies, as in Fig. 4a, for TabulaTrack (Causilo), CatBoost and HOCT. Bins with at least 10 links in fewer than two movies are left out, so HOCT’s line has a gap, as its probabilities are almost all close to 0 or 1. (b, c) ECE of TabulaTrack against HOCT (b) and against CatBoost as scorer (c), one point per movie (32 CTC, 3 bacteria), mean over seeds. TabulaTrack is below the diagonal on all 35 movies in (b), and on 15 of the 35 in (c). TabulaTrack and CatBoost use three seeds on the CTC and six on the bacteria, HOCT one run.

**Table S8.**
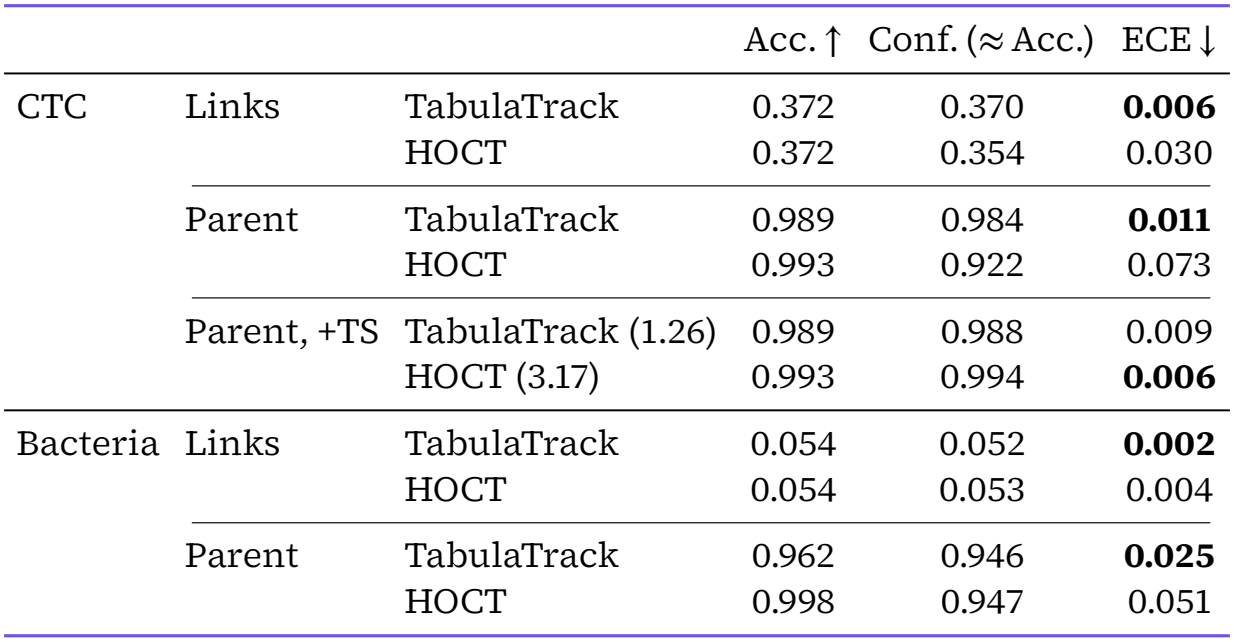
Calibration of the link probabilities, before the ILP. Mean over movies of the accuracy, the mean confidence and the expected calibration error (ECE); a calibrated confidence equals the accuracy. *Links* treats every candidate link as a yes/no prediction (accuracy is then the fraction of true links); *Parent* takes for each detection its most likely source or a new track. +TS fits a temperature on the other, annotated movie of the dataset (median *λ* in brackets), as a reference that needs labels; it is fitted on the most likely parent and only on the CTC, since HOCT’s bacteria checkpoint was trained on the training movies, which leaves no other annotated movie for fitting. TabulaTrack is also averaged over seeds (three on the CTC, six on the bacteria); HOCT is one run.

##### Scores

For TabulaTrack we reuse the probabilities saved by the comparison of scorers (Sec. 4.3): TabPFN-3.5 on the 32 CTC training movies with three seeds, and Causilo on the 3 bacteria validation movies with six seeds, both with the default class-balancing correction (Sec. S1.3). We evaluate 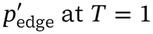 (Eq. (4)). For HOCT,^24^ we rerun the network exactly as for our baselines and keep its parental softmax: on the CTC, the checkpoint trained on the other movie of each dataset with five test-time augmentations; on the bacteria, the bacteria checkpoint with its own feature standardization, ILP weights and six augmentations. HOCT’s probability of a new track is one minus the sum over the candidate sources. As a check, the tracking scores of these runs equal one of the three cached baseline runs on 22 of the 32 CTC movies, lie within their range on 7 and differ by at most 0.001 OP_CLB_ on 3, the spread of the augmentations; on the bacteria they give 9.5, 0 and 0 AOGM, against 14.0, 0 and 0 for the baseline.

**Table S9.**
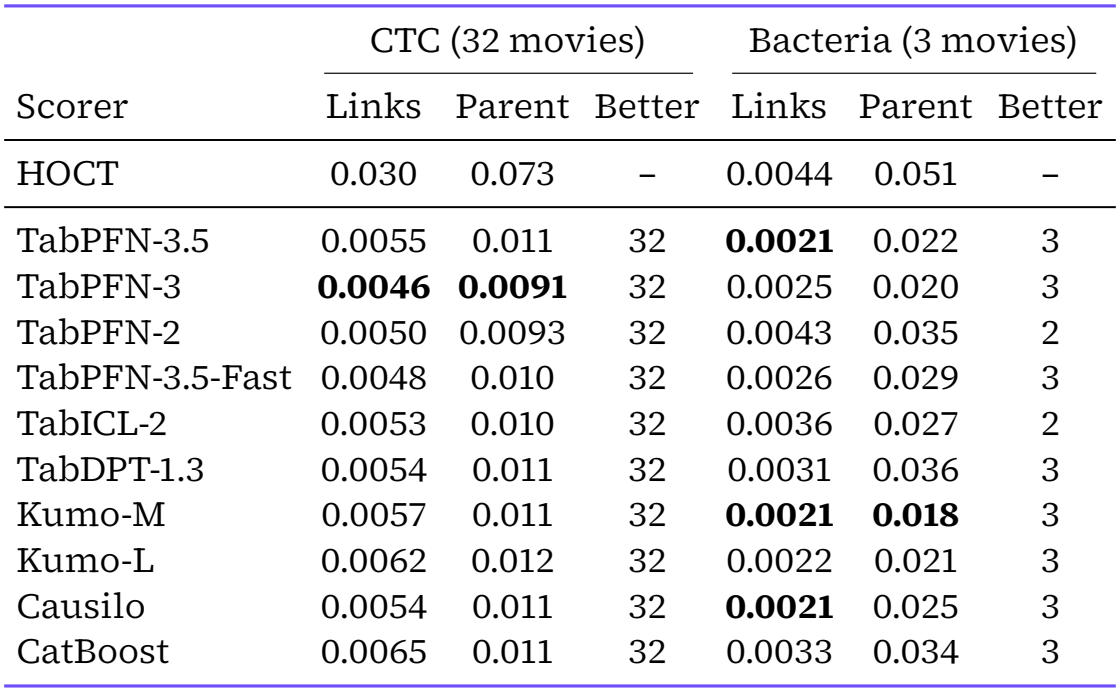
Calibration with every scorer, every candidate link and the most likely parent, before the ILP. ECE (lower is better), mean over movies and seeds. Each scorer replaces TabPFN-3.5 as in Sec. 4.3, with 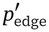 at *T* = 1. Better counts the movies on which the scorer has a lower ECE than HOCT for every link. Bacteria here uses each scorer, including TabPFN-3.5, on the same context. Three seeds on the CTC, six on the bacteria; HOCT is one run.

**Fig. S7.**
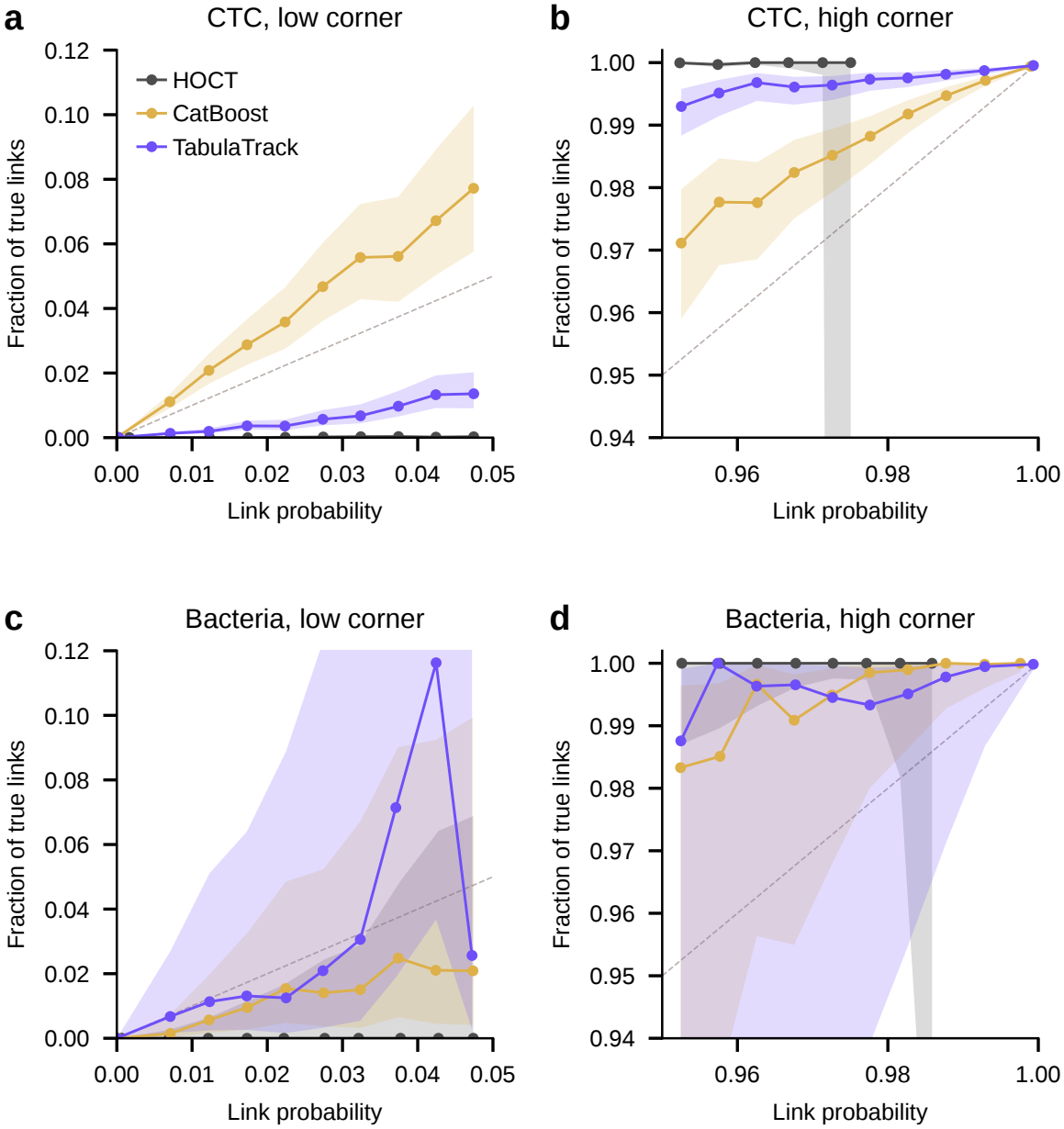
Calibration where most links are. Reliability diagrams, in 10 fine bins, of every candidate link with a probability below 0.05 (left) or above 0.95 (right), on the CTC (a, b) and the bacteria (c, d). All links of a domain are pooled per bin, and the band is the 95% Wilson interval of the fraction of true links, so it widens where a bin holds few links. Perfect calibration is shown for reference (dashed). TabulaTrack and CatBoost are counted once over their seeds (three on the CTC, six on the bacteria); HOCT is one run.

##### Measures

We evaluate two sets of predictions, both without the ILP. The first is every candidate link, with its probability as confidence and its presence in the ground truth as outcome (Figs. 4 and S6). The second follows the daughter-based mother classification of Paul *et al*.:^88^ each detection contributes its most likely class among its candidate sources and starting a new track, which is correct if it is the true source, or a new track when no candidate is true (Table S8). We bin the predictions into 15 equal bins of confidence and compute 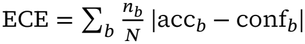, where *n*_*b*_ is the number of predictions in bin *b*, acc_*b*_ the fraction of them that are correct and conf_*b*_ their mean confidence.^88^ ECE is computed per movie and then averaged. Since it weighs each bin by its number of predictions, it is set almost entirely by the scores near 0 and near 1 (Fig. S7), which hold 79% and 19% of TabulaTrack’s CTC links and 95% and 5% of its bacteria links; the middle bins, which dominate the reliability diagrams, hold few of the links. The expected number of wrong choices in the second set is ∑ (1 − conf); we compare it with the actual number per movie, over the movies with at least one wrong choice. As a reference with labels, we fit one temperature per movie on the other movie of the dataset: *P*^*λ*^, renormalized over each detection’s classes, with *λ* chosen to minimize the cross-entropy of the true class. This equals a temperature of *T*/*λ* in Eq. (3). We fit it only on the CTC: the bacteria checkpoint of HOCT was trained on the training movies, so no other annotated movie is free for fitting.

##### Results

TabulaTrack has a lower ECE than HOCT on every movie, in both sets (Table S8 and Fig. S6). HOCT is underconfident: its most likely parent has a mean confidence of 0.922 and is right 99.3% of the time, against 0.984 and 98.9% for TabulaTrack. Its expected number of wrong choices is accordingly 16 times the actual one (median over movies), against 1.5 times for TabulaTrack and 1.15 for CatBoost. The fitted temperature is a diagnostic, not a competing method: it reuses the labels of the other movie to rescale the probabilities after the fact. It corrects HOCT (*λ* ≈ 3.2, which sharpens it, ECE 0.006) and barely changes TabulaTrack (*λ* ≈ 1.3, ECE 0.009), whose probabilities already sit close to the temperature that the annotated movie would choose. HOCT’s miscalibration is thus a matter of scale, which TabulaTrack gets right without this extra fit. This comes with caveats. First, calibration and ranking differ: HOCT’s most likely parent is right more often, on the CTC (99.3% against 98.9%) and more so on the bacteria (99.8% against 96.2%, Table S8). Second, in the set of all links, most links are false with a probability close to zero, which lowers the ECE of both methods; the order of the two methods is the same in both sets. Third, we measure before the ILP. On the links that the ILP selects, as in Paul et al.,^88^ both methods appear underconfident, since the ILP removes wrong links using global constraints that the probabilities do not see; such a measure mixes the scorer with the solver. At the default *T* = 4, TabulaTrack’s 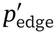 is flatter and underconfident; this temperature serves the ILP (Sec. 3.4), not calibration.

##### Corners

In the corners (Fig. S7), the CTC bins hold enough links for tight intervals. Below 0.05, TabulaTrack’s probabilities are somewhat too high (of its links at 0.04, about 1% are true), CatBoost’s too low (about 7%), and HOCT’s links are almost never true. Above 0.95, HOCT’s links are all true, TabulaTrack’s slightly more often than it says, and CatBoost lies closest to the diagonal. On the bacteria, the bins hold too few links to separate the methods.

##### Hard links

Global calibration is set by the many easy links, but tracking is decided by the few hard ones. We call a target hard when its true source is not the nearest of its candidates (3477 targets on the CTC, mostly in BF-C2DL-HSC, BF-C2DL-MuSC, Fluo-N3DH-CE and PhC-C2DL-PSC, and 1870 on the bacteria), and easy when it is. On easy targets, all three methods pick the true source in more than 99% of cases. On hard CTC targets, HOCT picks it in 80%, TabulaTrack in 69% and CatBoost in 61% (Fig. S8); on the bacteria, 100%, 98% and 95%. On the training movies, HOCT and TabulaTrack nevertheless track equally well (Table S6), so the solver and the post-processing presumably recover much of this gap. On these targets, however, TabulaTrack and CatBoost are overconfident (mean confidence 0.78 and 0.83 on the CTC), while HOCT stays underconfident (0.66).

##### Other scorers

Every tabular model of Sec. 4.3 gives calibrated probabilities in the same way (Table S9): on the CTC, each has a lower ECE than HOCT on all 32 movies, and on the bacteria on at least 2 of the 3. This includes CatBoost, which is fitted anew on each context without any pretraining. Its ECE per movie (0.0065 on the CTC) is close to that of TabPFN-3.5 (0.0055), and when all CTC links are pooled it is the lowest of all (0.0016 against 0.0045), because the pooled bins are dominated by the largest datasets. Calibration therefore comes from scoring with labelled links of the same dataset, which every scorer shares, and not from pretraining, which shows up in the tracking accuracy instead (Fig. 3).

**Fig. S8.**
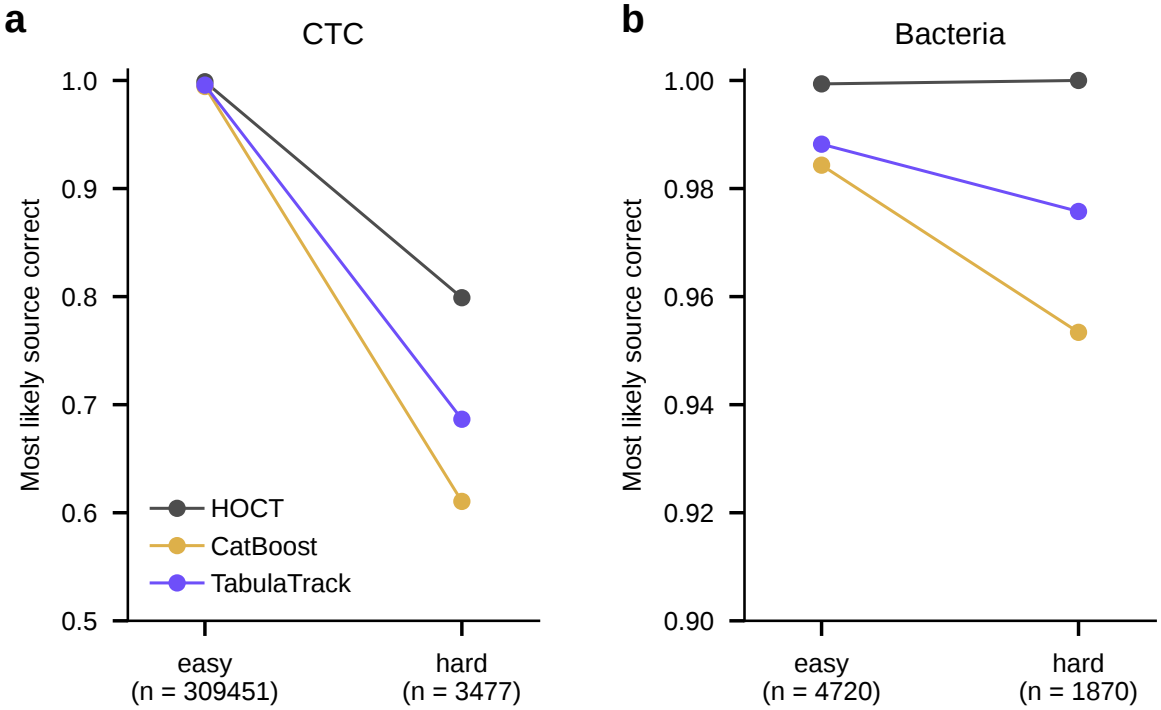
Hard links decide the ranking. Fraction of detections whose most likely source is the true one, before the ILP, for easy targets (the true source is the nearest of at least two candidates) and hard targets (it is not), on the CTC (a) and the bacteria (b). All targets of a domain are pooled. TabulaTrack and CatBoost are averaged over seeds (three on the CTC, six on the bacteria); HOCT is one run.

##### Trackastra

We do not include Trackastra,^23^ although its association scores are also a parental softmax, for three reasons. First, it builds its own candidate links from the masks, so its probabilities would have to be mapped onto our candidate graphs, and the two sets of links would not be the same. Second, its released models were trained on public data that includes the CTC training movies, so its calibration on these movies would not reflect unseen data; for HOCT we avoid this with the checkpoints trained on the other movie. Third, without such checkpoints we cannot apply the same protocol on the bacteria. Paul *et al*.^88^ report the calibration of Trackastra on the links its solver selects.

#### S2.6 De-novo tracking

**Fig. S9.**
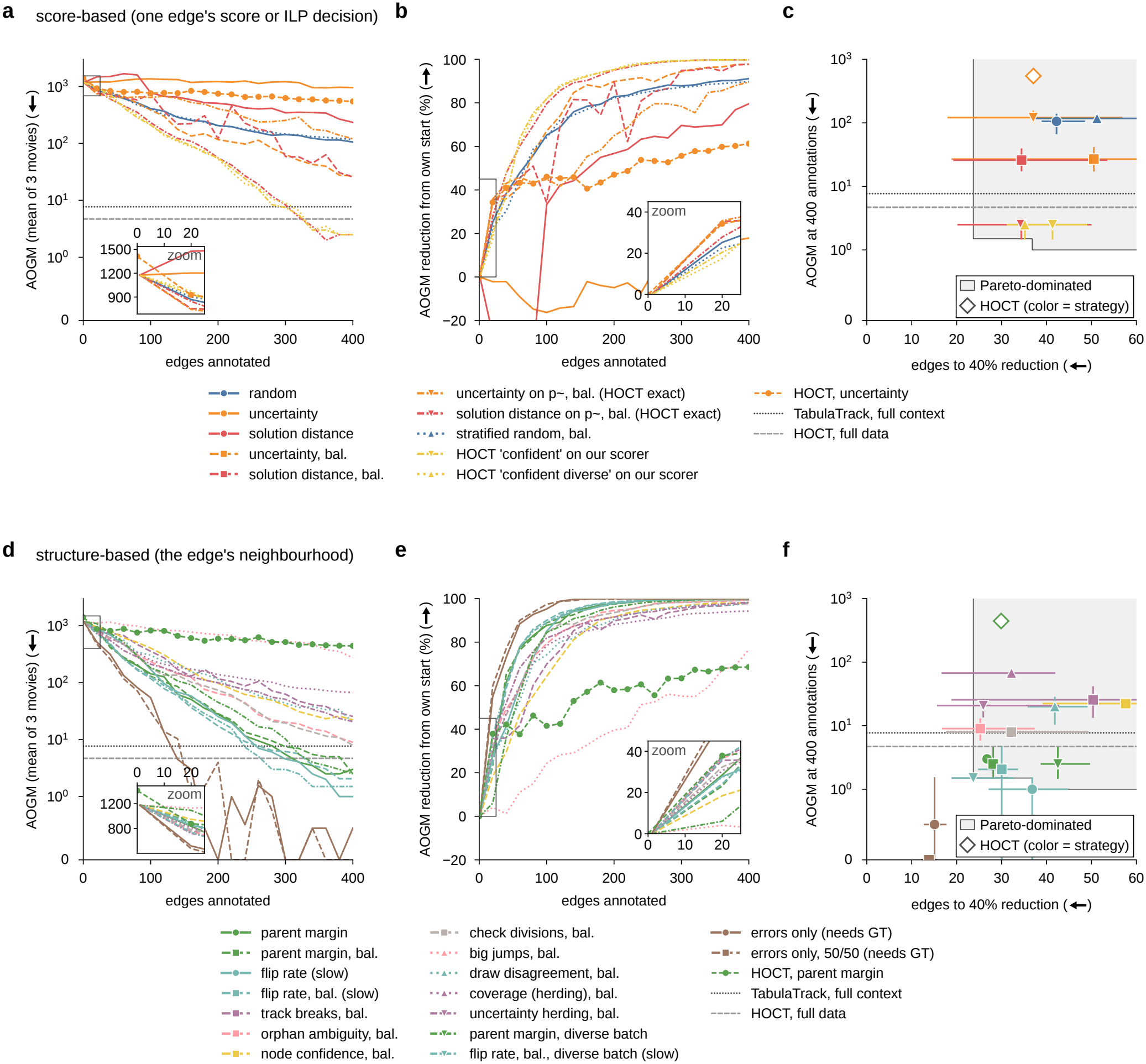
Every edge-suggestion strategy for de-novo tracking. Protocol as in Fig. 5, from one annotated link with 20 links per round, mean of the 3 bacteria validation movies. Strategies in (a–c) rank a link by its own score or ILP decision, those in (d–f) use the link’s neighbourhood. (a, d) AOGM against annotated links. (b, e) Reduction from each strategy’s own start. (c, f) Links needed for a 40% reduction against AOGM after 400 links, with the seed range (error bars) and the Pareto-dominated region (grey, oracle excluded). *bal*. takes half of each batch from the links the ILP selected; 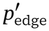 ranks on the normalized scores, as in HOCT. *Errors only* needs the ground truth and is a lower bound. *Slow* strategies run eight extra ILP solves per round, 2.7 to 5.6× the run time of parent margin. HOCT fine-tuning (diamonds and dashed lines) follows the same protocol. TabulaTrack is the mean of three seeds, HOCT one run. Every strategy in Table S10.

**Table S10.**
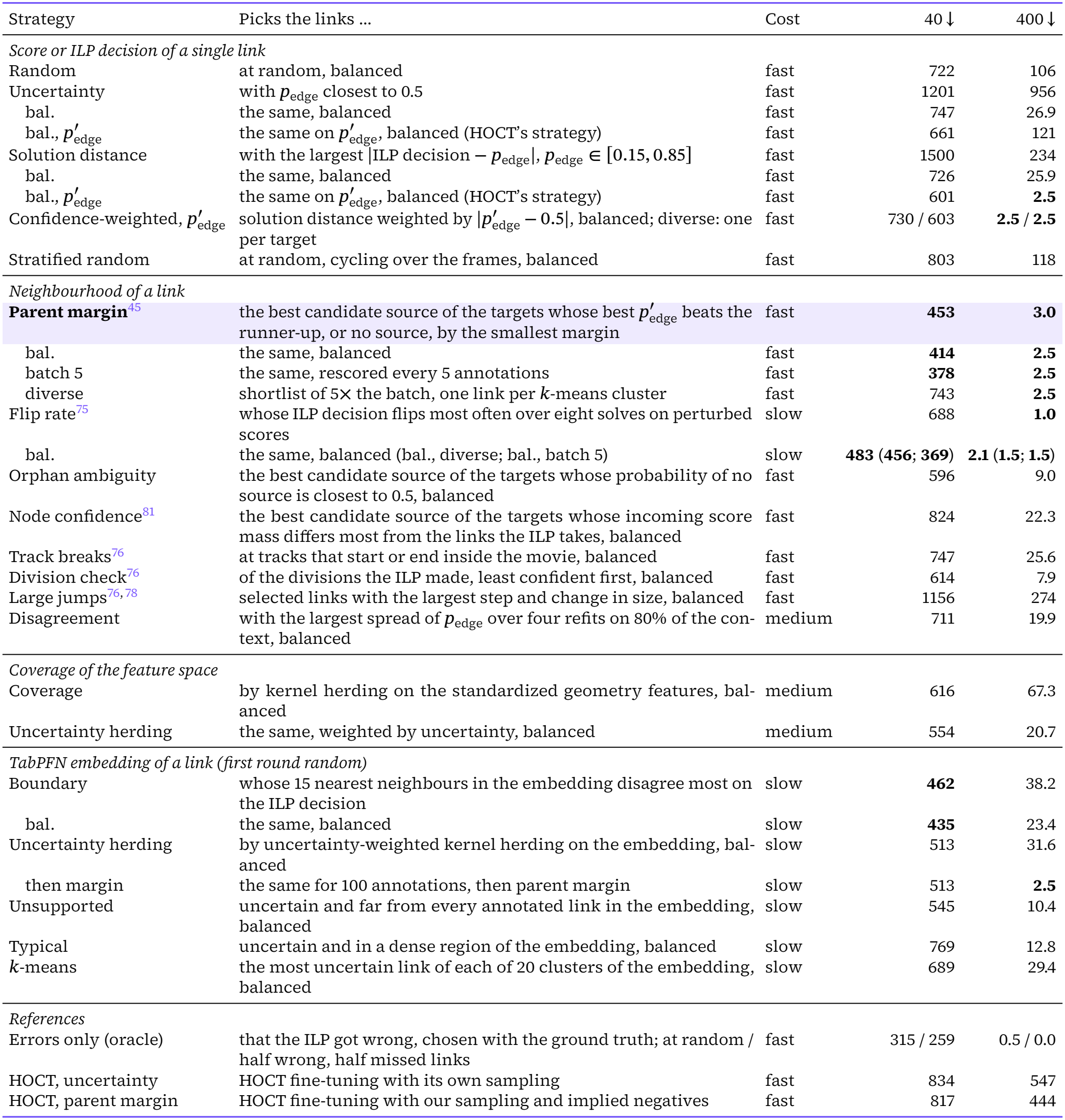
Edge-suggestion strategies for de-novo tracking. Mean AOGM of the three bacteria validation movies after 40 and 400 annotated links, three seeds, from one annotated link (lower is better). The cost per round is *fast* with one fit and one ILP solve, *medium* with a few extra fits, and *slow* with eight extra ILP solves (2.7 to 5.6× the run time of parent margin) or, for the embedding strategies, an extra TabPFN-3.5 fit and embedding of every link per round (2.9 to 3.6× the time per round of parent margin on one RTX 3090, Fig. S11e). Shaded purple: parent margin, the strategy we use; bold: below 500 AOGM after 40 links and at most 3.0 after 400 links, oracle excluded.

| Strategy | Picks the links ... | Cost | 40 ↓ | 400 ↓ |
|---|---|---|---|---|
| *Score or ILP decision of a single link* |  |  |  |  |
| Random | at random, balanced | fast | 722 | 106 |
| Uncertainty | with *p*<sub>edge</sub> closest to 0.5 | fast | 1201 | 956 |
| bal. | the same, balanced | fast | 747 | 26.9 |
| bal., *p*′<sub>edge</sub> | the same on *p*′<sub>edge</sub>, balanced (HOCT’s strategy) | fast | 661 | 121 |
| Solution distance | with the largest \|ILP decision − *p*<sub>edge</sub>\|, *p*<sub>edge</sub> ∈ [0.15, 0.85] | fast | 1500 | 234 |
| bal. | the same, balanced | fast | 726 | 25.9 |
| bal., *p*′<sub>edge</sub> | the same on *p*′<sub>edge</sub>, balanced (HOCT’s strategy) | fast | 601 | **2.5** |
| Confidence-weighted, *p*′<sub>edge</sub> | solution distance weighted by \|*p*′<sub>edge</sub> − 0.5\|, balanced; diverse: one per target | fast | 730 / 603 | **2.5** / **2.5** |
| Stratified random | at random, cycling over the frames, balanced | fast | 803 | 118 |
| *Neighbourhood of a link* |  |  |  |  |
| **Parent margin**<sup>45</sup> | the best candidate source of the targets whose best *p*′<sub>edge</sub> beats the runner-up, or no source, by the smallest margin | fast | **453** | **3.0** |
| bal. | the same, balanced | fast | **414** | **2.5** |
| batch 5 | the same, rescored every 5 annotations | fast | **378** | **2.5** |
| diverse | shortlist of 5× the batch, one link per *k*-means cluster | fast | 743 | **2.5** |
| Flip rate<sup>75</sup> | whose ILP decision flips most often over eight solves on perturbed scores | slow | 688 | **1.0** |
| bal. | the same, balanced (bal., diverse; bal., batch 5) | slow | **483** (**456**; **369**) | **2.1** (**1.5**; **1.5**) |
| Orphan ambiguity | the best candidate source of the targets whose probability of no source is closest to 0.5, balanced | fast | 596 | 9.0 |
| Node confidence<sup>81</sup> | the best candidate source of the targets whose incoming score mass differs most from the links the ILP takes, balanced | fast | 824 | 22.3 |
| Track breaks<sup>76</sup> | at tracks that start or end inside the movie, balanced | fast | 747 | 25.6 |
| Division check<sup>76</sup> | of the divisions the ILP made, least confident first, balanced | fast | 614 | 7.9 |
| Large jumps<sup>76,78</sup> | selected links with the largest step and change in size, balanced | fast | 1156 | 274 |
| Disagreement | with the largest spread of *p*<sub>edge</sub> over four refits on 80% of the con-text, balanced | medium | 711 | 19.9 |
| *Coverage of the feature space* |  |  |  |  |
| Coverage | by kernel herding on the standardized geometry features, bal-anced | medium | 616 | 67.3 |
| Uncertainty herding | the same, weighted by uncertainty, balanced | medium | 554 | 20.7 |
| *TabPFN embedding of a link (first round random)* |  |  |  |  |
| Boundary | whose 15 nearest neighbours in the embedding disagree most on the ILP decision | slow | **462** | 38.2 |
| bal. | the same, balanced | slow | **435** | 23.4 |
| Uncertainty herding | by uncertainty-weighted kernel herding on the embedding, bal-anced | slow | 513 | 31.6 |
| then margin | the same for 100 annotations, then parent margin | slow | 513 | **2.5** |
| Unsupported | uncertain and far from every annotated link in the embedding, balanced | slow | 545 | 10.4 |
| Typical | uncertain and in a dense region of the embedding, balanced | slow | 769 | 12.8 |
| *k*-means | the most uncertain link of each of 20 clusters of the embedding, balanced | slow | 689 | 29.4 |
| *References* |  |  |  |  |
| Errors only (oracle) | that the ILP got wrong, chosen with the ground truth; at random / half wrong, half missed links | fast | 315 / 259 | 0.5 / 0.0 |
| HOCT, uncertainty | HOCT fine-tuning with its own sampling | fast | 834 | 547 |
| HOCT, parent margin | HOCT fine-tuning with our sampling and implied negatives | fast | 817 | 444 |

#### S2.7 Embedding of the candidate links

**Fig. S10.**
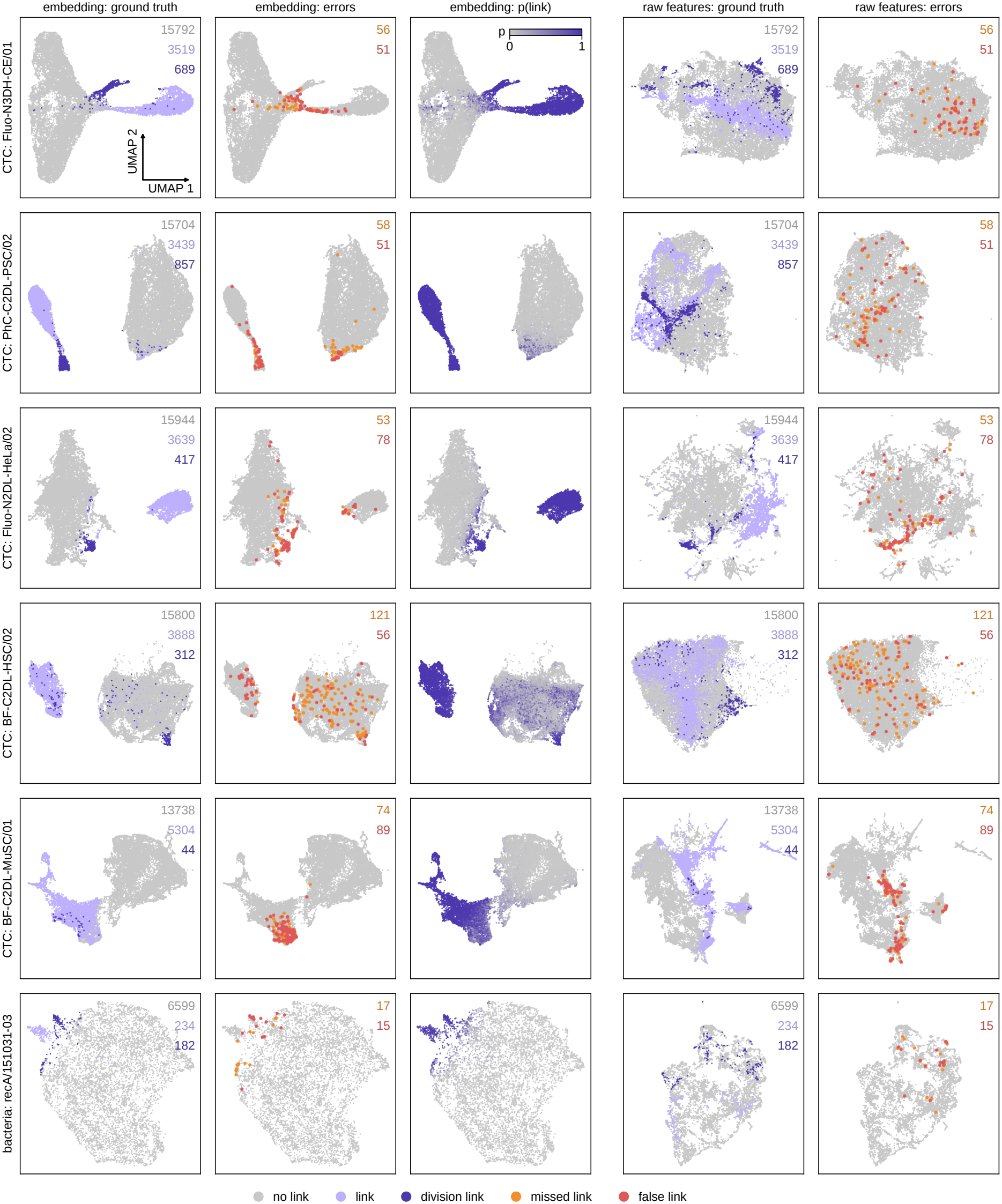
TabPFN separates links, divisions and no-links. UMAP^97^ of the candidate links of one movie per row, in the TabPFN-3.5 embedding (left three columns) and in the standardized input features (right two columns). The columns show the ground truth (no link, link, division link), the errors of TabulaTrack after the ILP (missed and false links) and the link probability *p*_edge_ (mean over the three context draws); numbers give the links per class in the panel. Only the links of the tracked movie are shown, at most 20,000 per movie; every division link and every error is kept and the remaining links are a random sample, so divisions and errors are over-represented and the no-link and link counts are those of the sample. On the bacteria, the whole pipeline of this figure uses TabPFN-3.5, as Causilo exposes no embedding. The UMAP is fitted on the context and query rows; only query rows are shown. Context draw and UMAP use seed 0.

The embedding is the 1024-dimensional vector of Sec. S1.9 (paragraph “Embeddings”), here with the first context draw of the default configuration. In it, links, division links and no-links form separate regions on every movie of Fig. S10; in the input features, they mix. The errors of TabulaTrack lie where these regions meet: at the junction of the three regions on Fluo-N3DH-CE, around the division links on Fluo-N2DL-HeLa and the bacteria, and on PhC-C2DL-PSC at the division end of the link region and the tip of the no-link region. BF-C2DL-HSC is the exception: its missed links are spread through the no-link region.

**Fig. S11.**
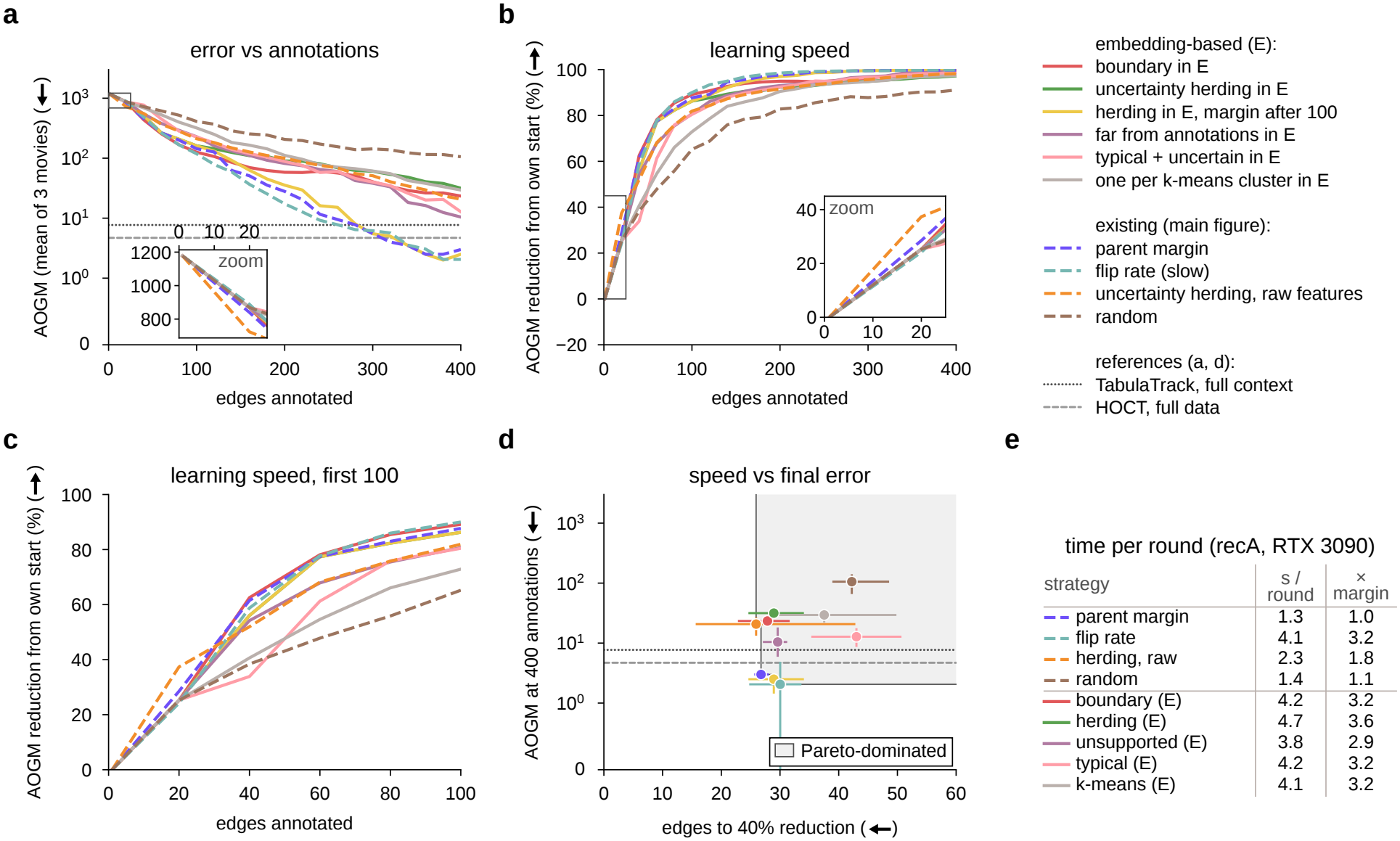
Edge suggestion from the TabPFN embedding. Protocol as in Fig. 5, from one annotated link with 20 links per round, mean of the 3 bacteria validation movies. We compare strategies that rank links in the TabPFN-3.5 embedding of the candidate links under the current annotations (solid) with the strategies of Fig. 5 and uncertainty herding on the raw features (dashed). (a) AOGM against annotated links. (b) Reduction from each strategy’s own start. (c) The same over the first 100 links. (d) Links needed for a 40% reduction against AOGM after 400 links, with the seed range (error bars) and the Pareto-dominated region (grey). (e) Time per round on recA/151031-03 (one NVIDIA GeForce RTX 3090, 24 GB; picking, fit, scoring, ILP solve and evaluation; mean of the first two rounds), and its ratio to parent margin; the embedding strategies fit TabPFN-3.5 and embed every link in addition. Ranking by the embedding boundary keeps pace with parent margin and flip rate over the first 100 links but ends higher; switching from herding to parent margin after 100 links reaches the same final error. Three seeds. Every strategy in Table S10.

#### S2.8 De-novo tracking on four new datasets

**Table S11.** De-novo tracking on four new datasets, every run. OP_CLB_ (higher is better) after 20 and 400 annotated links; protocol as in Fig. 6, only links between consecutive frames (TabulaTrack without gap bridging, HOCT without its multi-frame candidates). Mean over the movies of each dataset; TabulaTrack is the mean of three seeds, HOCT one run. With the *CTC bank*, TabulaTrack starts from about 230 annotated links of the 32 CTC training movies, kept in full or reduced by one bank annotation per new label (replaced); run with uncertainty and parent margin only (–). All rows use implied negatives. Best per dataset and column in bold, and best per dataset after 20 and after 400 links shaded purple (flip rate excluded, three times the cost per round). DeepSea C2C12 (9 movies) and bronchial epithelial cells (2 movies),^90^ crustacean leg,^91^ *Drosophila* (first 30 frames);^92^ four of the six bronchial movies are left out because their ground truth is inconsistent (a cell with two true parents, or an AOGM of 12.5 when the ground truth is scored against itself).

|  | uncertainty |  | parent margin |  | flip rate |  | random |  |
| Links annotated | 20 | 400 | 20 | 400 | 20 | 400 | 20 | 400 |
|---|---|---|---|---|---|---|---|---|
| *DeepSea C2C12* (9 movies) |  |  |  |  |  |  |  |  |
| TabulaTrack | .736 | .939 | .684 | .914 | .681 | **.926** | .775 | **.843** |
| + CTC bank, kept | **.848** | **.944** | .817 | **.919** | – | – | – | – |
| + CTC bank, replaced | .831 | .940 | .815 | .914 | – | – | – | – |
| HOCT | .829 | .893 | **.843** | .885 | **.835** | .890 | **.842** | .822 |
| *DeepSea bronchial* (2 movies) |  |  |  |  |  |  |  |  |
| TabulaTrack | .726 | .948 | .728 | **.917** | .742 | **.950** | **.853** | **.904** |
| + CTC bank, kept | **.897** | **.950** | **.795** | .902 | – | – | – | – |
| + CTC bank, replaced | .896 | .947 | .790 | .911 | – | – | – | – |
| HOCT | .844 | .899 | .777 | .866 | **.838** | .913 | .804 | .797 |
| *Crustacean leg* (1 movie) |  |  |  |  |  |  |  |  |
| TabulaTrack | .686 | .871 | .671 | .728 | .655 | **.877** | .681 | .717 |
| + CTC bank, kept | .693 | .856 | .706 | .765 | – | – | – | – |
| + CTC bank, replaced | .693 | **.879** | .710 | .737 | – | – | – | – |
| HOCT | **.808** | .858 | **.771** | **.810** | **.752** | .829 | **.739** | **.720** |
| *Drosophila* (1 movie) |  |  |  |  |  |  |  |  |
| TabulaTrack | .791 | **.923** | .760 | .777 | .750 | **.925** | .803 | .809 |
| + CTC bank, kept | **.851** | .918 | .850 | **.844** | – | – | – | – |
| + CTC bank, replaced | .819 | .919 | **.851** | .777 | – | – | – | – |
| HOCT | .846 | .822 | .754 | .818 | **.824** | .818 | **.816** | **.817** |

#### S2.9 Bacteria benchmark

The bacteria benchmark consists of *E. coli* movies,^89^ dense monolayers with frequent divisions, split into 22 training, 3 validation and 6 test movies (Table S2). The 22 training movies form the context pool, and the pipeline differs from the CTC only as described in Sec. S1.7. Every decision about the pipeline was made on the training and validation movies. We report the AOGM per test movie, with its addition and deletion parts and the division F1 (Sec. S1.8), and compare with HOCT and with the Trackastra variants of Achard^98^ (Table S12).

TabulaTrack reaches an AOGM of 29.3 ± 2.6 per test movie, well ahead of the released general Trackastra model (49.6). Its version with SAM2.1 image features, released by the same authors, reaches 6.5 (the mean over three training runs reported in Achard^98^), close to HOCT (6.4). Retrained on the bacteria alone, Trackastra with the same kind of hand-crafted features as ours reaches 22.0 (11.3 with dropout), and 7.0 with SAM2.1 features. TabulaTrack scores every link on its own, from the features of its two detections, whereas the transformer of HOCT attends over the whole candidate graph and sees all competitors of a link at once. This helps, but it has to be learned, from every link of the 22 training movies, while the context of TabulaTrack holds about a fifth of their true links (Table S3). Most errors fall where the colonies are densest: 64% of them occur in the last five frames, when a colony has grown from a few cells to 250–360 tightly packed ones (Fig. S12). On the validation movies, TabulaTrack reaches 7.7 ± 1.6 against 4.7 for HOCT (Table S13).

**Table S12.**
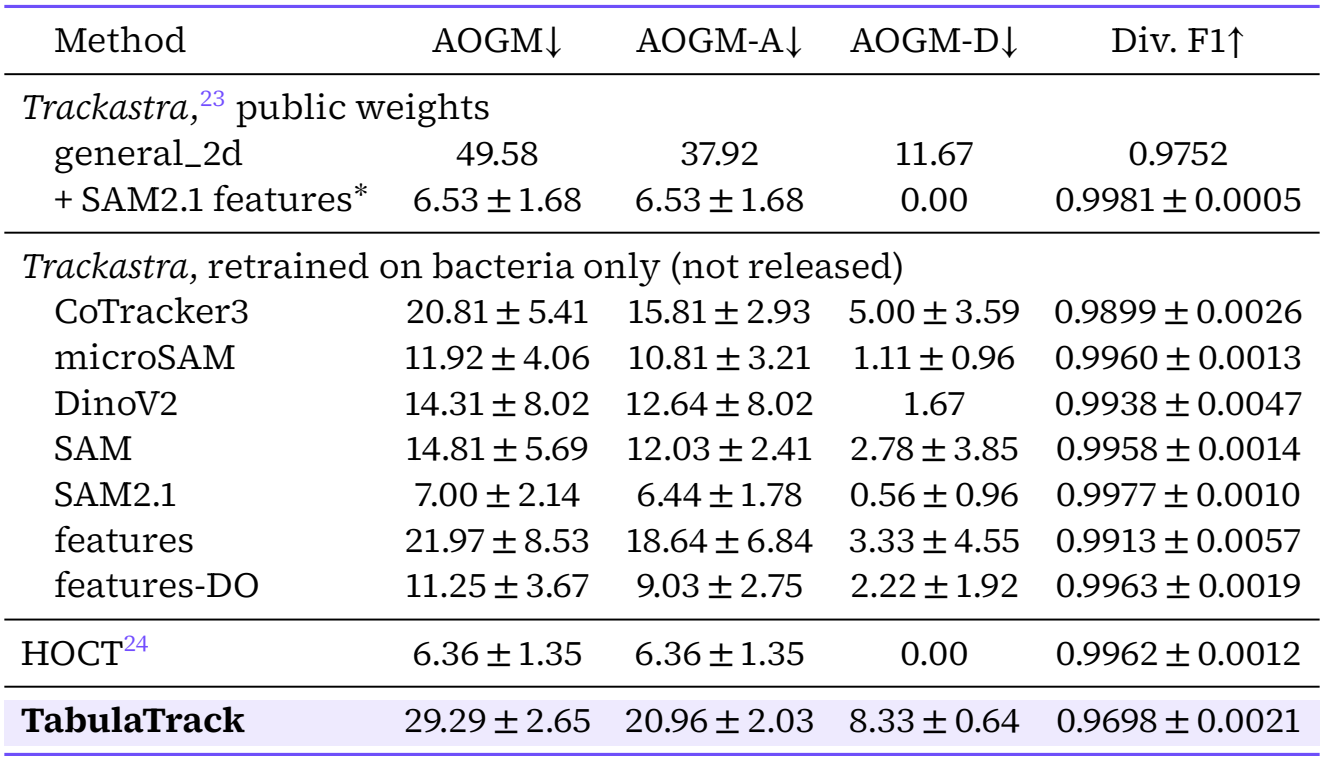
Bacteria benchmark, test set. AOGM and its addition (A) and deletion (D) parts, lower is better, and division F1, higher is better; mean ± s.d. over runs (six seeds for TabulaTrack, each averaging three context draws, with the Causilo scorer). Public weights are the only released Trackastra models, trained on a broad mix of 2D data that includes bacteria movies of van Vliet et al.^89^ Models retrained on bacteria are those of Achard,^98^ trained on the bacteria training movies only, which differ in the features of each detection, hand-crafted only (features, and features-DO with dropout) or with the embeddings of a pretrained vision model. All Trackastra rows link greedily; numbers from Achard,^98^ a Master’s thesis, not peer reviewed. ^∗^The released SAM2.1 model comes from the same work;^98^ its row is the mean over three training runs reported there, not the released checkpoint itself. TabulaTrack is shaded purple. Per movie in Table S13.

| Method | AOGM↓ | AOGM-A↓ | AOGM-D↓ | Div. F1↑ |
|---|---|---|---|---|
| *Trackastra*,<sup>23</sup> public weights |  |  |  |  |
| general_2d | 49.58 | 37.92 | 11.67 | 0.9752 |
| + SAM2.1 features* | 6.53 ± 1.68 | 6.53 ± 1.68 | 0.00 | 0.9981 ± 0.0005 |
| *Trackastra*, retrained on bacteria only (not released) |  |  |  |  |
| CoTracker3 | 20.81 ± 5.41 | 15.81 ± 2.93 | 5.00 ± 3.59 | 0.9899 ± 0.0026 |
| microSAM | 11.92 ± 4.06 | 10.81 ± 3.21 | 1.11 ± 0.96 | 0.9960 ± 0.0013 |
| DinoV2 | 14.31 ± 8.02 | 12.64 ± 8.02 | 1.67 | 0.9938 ± 0.0047 |
| SAM | 14.81 ± 5.69 | 12.03 ± 2.41 | 2.78 ± 3.85 | 0.9958 ± 0.0014 |
| SAM2.1 | 7.00 ± 2.14 | 6.44 ± 1.78 | 0.56 ± 0.96 | 0.9977 ± 0.0010 |
| features | 21.97 ± 8.53 | 18.64 ± 6.84 | 3.33 ± 4.55 | 0.9913 ± 0.0057 |
| features-DO | 11.25 ± 3.67 | 9.03 ± 2.75 | 2.22 ± 1.92 | 0.9963 ± 0.0019 |
| HOCT<sup>24</sup> | 6.36 ± 1.35 | 6.36 ± 1.35 | 0.00 | 0.9962 ± 0.0012 |
| **TabulaTrack** | 29.29 ± 2.65 | 20.96 ± 2.03 | 8.33 ± 0.64 | 0.9698 ± 0.0021 |

**Fig. S12.**
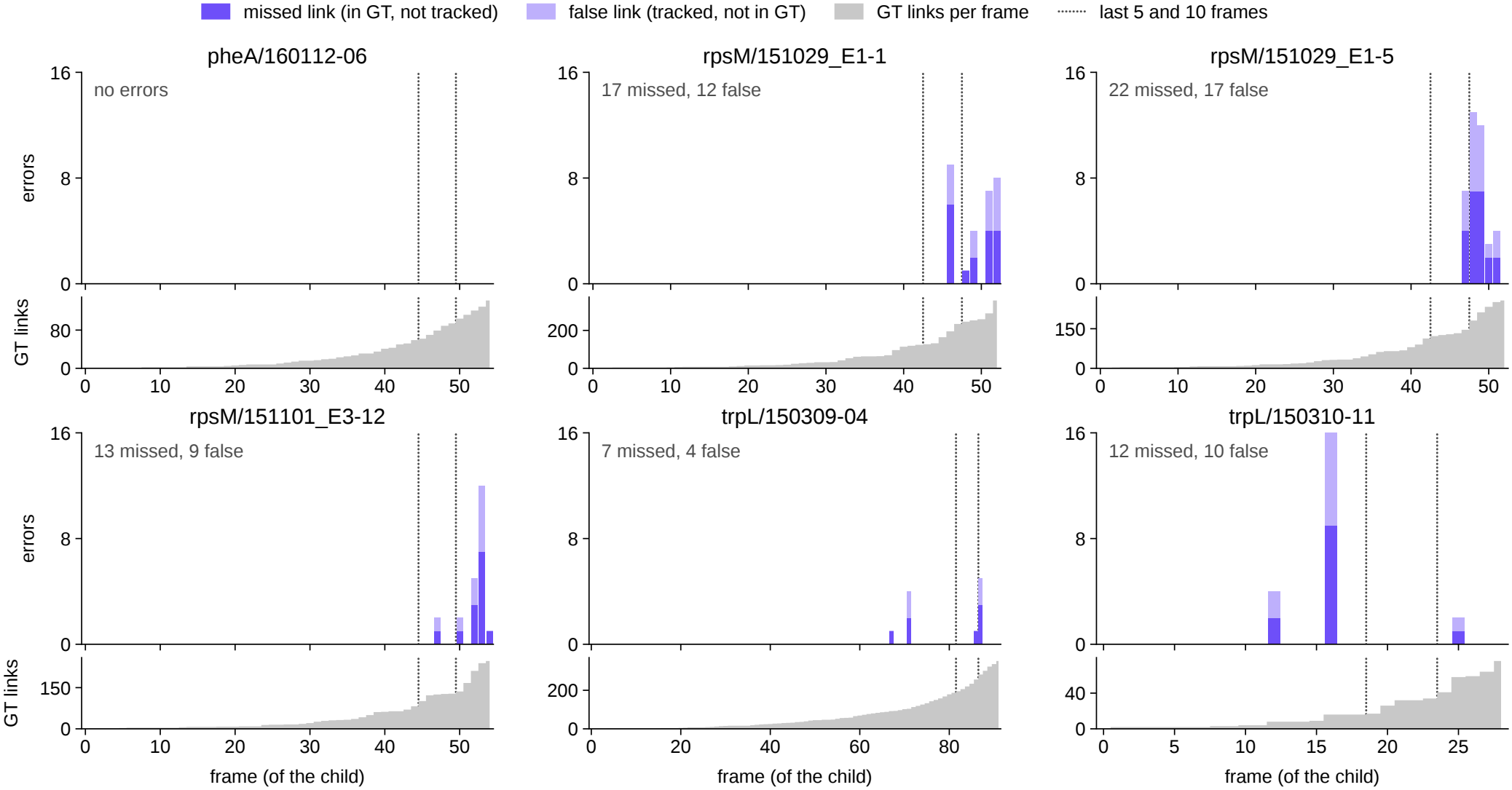
Where TabulaTrack errs on the bacteria test movies. Missed links (in the ground truth, not tracked) and false links (tracked, not in the ground truth) per movie and frame of the target, with the number of true links per frame below. Dotted lines mark the last 10 and the last 5 frames, and the totals per movie are in the top left of each panel. One context draw (seed 0).

**Table S13.** Bacteria benchmark, per movie. AOGM per movie (lower is better) on the validation and test movies. TabulaTrack uses the Causilo scorer, mean ± s.d. over six seeds. HOCT is one run of the bacteria model of Bragantini et al.^24^ on the same detections (test mean 4.9; the 6.4 of Table S12 is the published value). Mean is over the movies of each split.

| Movie | HOCT | TabulaTrack |
|---|---|---|
| *Validation* |  |  |
| recA/151031-03 | 14.0 | 21.9 ± 3.9 |
| trpL/150428-08 | 0.0 | 0.0 ± 0.0 |
| trpL/151021-11 | 0.0 | 1.2 ± 1.6 |
| Mean | 4.7 | 7.7 ± 1.6 |
| *Test* |  |  |
| pheA/160112-06 | 0.0 | 0.0 ± 0.0 |
| rpsM/151029_E1-1 | 14.5 | 48.4 ± 6.9 |
| rpsM/151029_E1-5 | 0.0 | 49.6 ± 10.3 |
| rpsM/151101_E3-12 | 10.0 | 35.8 ± 4.6 |
| trpL/150309-04 | 5.0 | 9.7 ± 4.6 |
| trpL/150310-11 | 0.0 | 32.3 ± 2.1 |
| Mean | 4.9 | 29.3 ± 2.6 |

### S3 Supplementary videos

The videos are available at doi.org/10.5281/zenodo.25105655.

Video S1. **The 16 CTC datasets**,^5, 6^ the movie version of Fig. S1 (file `SI_video_S1.mp4`). The training movie 01 of each dataset, in a grid of 6 ×3 tiles, 2D datasets first and then 3D as maximum projections over *z*. Each tile plays the annotated range of frames, evenly subsampled to at most 300 frames, so that every movie lasts 10 s at 30 frames per second; movies with fewer frames show each frame for longer. The frame index *t* is in the lower left. Colours show the ground-truth detections that TabulaTrack links, as in Fig. S1, but here a colour follows one cell over time: a cell keeps its random colour until it divides, and each daughter gets a new one. Each tile is cropped around its centre to fill its cell of the grid; contrast stretched per frame (1st to 99.5th percentile). Scale bars from the pixel sizes of the CTC.

Video S2. **The bacteria and the four datasets of Fig. 6**, the movie version of Fig. S2 (file `SI_video_S2.mp4`), with the same movies and frame ranges. The 2D datasets are in the top row, the 3D datasets below as maximum projections over *z*. Frames, colours, cropping, contrast and scale bars as in Video S1; no scale bar for DeepSea, whose pixel size is not published.

Video S3. **Interactive de-novo tracking in napari**^99^ (file `SI_video_S3.mp4`). A de-novo session on the bacteria validation movie trpL/150428-08,^89^ in a napari widget: TabulaTrack starts from a single annotated link, suggests links by parent margin, and is rerun on the labelled links of this movie (Causilo scorer, bacteria solver settings) after every 10 answers, half the 20 of Fig. 5. The answers come from the ground truth, as for the simulated annotator of Sec. S1.9. Two plots in the widget follow the AOGM (log scale) and the number of wrong links, which fall from 1112 AOGM and 578 wrong links after the first link to 0 after 290 answers. The first round of questions is shown slowly, the second at twice the speed; the video then fast-forwards over the remaining rounds, four times faster from 80 answers on, up to the first round without errors (1 min 54 s in total).

